# Prior, not prediction: what a cell-perturbation foundation model returns for cadmium

**DOI:** 10.64898/2026.12.07.771870

**Authors:** Yaoyao Dong, Mingzheng Li, Mengyao Yin, Wenjie Sun, C. Yan Cheng, Congying Xie, Linxi Li

**Affiliations:** The Second Affiliated Hospital and Yuying Children’s Hospital of Wenzhou Medical University, Department of Pharmacy, Wenzhou 325000, China; The Second Affiliated Hospital and Yuying Children’s Hospital of Wenzhou Medical University, Zhejiang Engineering Research Center for Innovation and Application of Intelligent Radiotherapy Technology, Wenzhou 325000, China; Sir Run Run Shaw Hospital, Zhejiang University School of Medicine, Department of Urology and Andrology, Hangzhou 310016, China; The First Affiliated Hospital of Wenzhou Medical University, Department of Radiation and Medical Oncology, Wenzhou 325000, China

**Author notes:** Corresponding author: Linxi Li,.

## Abstract

Cell-perturbation foundation models are proposed as new approach methodologies, yet are judged by one summary metric against one signature. We audited the chemical arm of CellGemma on cadmium, using an independent rat Sertoli-cell transcriptome as ground truth and a panel of a vehicle, unrelated compounds and an isostructural metal-chloride series. Most of what the model returned was not a response to the input: a median of 58% of every predicted down-regulated set, and 76% under a second decoder, belonged to a fixed group of 1,000 genes that the decoder predicts to fall whatever the input, against a chance level of 5.1%. The remainder was a coarse category that did not survive a change of decoder. Cadmium could not be separated from its vehicle or from two unrelated compounds, differences of 0.002 to 0.027 with fully nested intervals. It separated from the other metal chlorides under the first decoder, every cadmium run above every metal, but not under the second, where the permutation test fell to 0.055. Most runs fell below the required 100-gene overlap. The intervals are the central result: they span 0.21 to 0.26 at the standard budget, wider than every difference the design was built to test, and an eight-fold budget narrowed them only to 0.10 to 0.14 without improving accuracy. A model whose output is mostly its own prior, and whose apparent knowledge dissolves when the decoder changes, cannot be judged by one prediction against one reference.

**Plain language summary:** Computer models that predict how cells respond to chemicals are being offered as replacements for some animal experiments. Before a model can replace anything, we need to know what it is actually doing. We asked one such model about cadmium, a metal that damages the testis, and compared its answers with a laboratory experiment on rat testis cells. The first surprise was that most of the answer had nothing to do with cadmium. Well over half of the genes the model said would switch off sit on a fixed list that it says will switch off for any chemical at all. That is a default, not a finding. The second surprise was what the model could and could not tell apart. It could not tell cadmium from the harmless liquid used to dissolve it, nor from two unrelated drugs. It could tell cadmium from other metals, every single time, which looked like it had learned something real. So we changed one setting: which part of the model writes the answer. The metals then stopped separating from cadmium, and the answer looked even more like a default than before. Of the two things that had looked like knowledge, only the default survived. Judged as a prediction of what cadmium does to a cell, the model fails. Judged as a machine that repeats its own lists whatever it is asked, it does exactly what one would expect — and that is worth knowing before anyone builds a toxicology service on it.

## 1. Introduction

Cell-perturbation foundation models, trained on large compendia of chemical and genetic screens, now offer something that classical toxicology has never had: a prediction of how a cell will respond to a compound it has not seen (Google DeepMind, 2026a). The class is broad — single-cell foundation models pretrained on tens of millions of profiles (Cui et al., 2024; Theodoris et al., 2023; Hao et al., 2024) and perturbation-specific models trained to predict transcriptional outcomes (Roohani et al., 2024; Lotfollahi et al., 2023; Hetzel et al., 2022) — and the appeal for safety assessment is direct. If such a model were reliable, compounds could be ranked and mechanisms proposed before any animal is dosed, precisely the kind of replacement that the Three Rs framework has pursued since Russell and Burch (1959). Regulators and funders have accordingly begun to treat these models as candidate new approach methodologies (NAMs), first through the ToxCast and Tox21 screening programmes (Dix et al., 2007; Tice et al., 2013) and now through AI virtual-cell platforms proposed for environmental perturbation (Ukaegbu et al., 2026). A recent call argues that NAMs of every kind need field testing before regulatory use (Bloch et al., 2024), and the question these models now face is no longer whether they can be run, but whether their outputs mean anything.

The evidence base, however, is thinner than the promise. Single-cell drug-response models are still largely assessed by expression reconstruction (Li et al., 2026a), and a systematic comparison across 25 datasets concluded that the field still lacks a task-spanning assessment of how its models behave (Li et al., 2026b), and a leakage-aware benchmark has shown that much of the apparent performance of these models depends on how chemical and cellular generalisation are held out (Lin et al., 2026). Evaluations typically report a single summary metric — an AUC against one reference signature, or a correlation with one dataset — for a single, well-characterized perturbation. That design cannot distinguish a model that has learned biology from one that has learned to restate its input, and it has no way of detecting a model that returns much the same answer to every question. The problem is not specific to biology. A summary metric can be blind to the strategy a model actually uses, so that a model which scores well has still not been shown to have learned the task (Lapuschkin et al., 2019; Geirhos et al., 2020); the area under the ROC curve in particular is a problematic way to summarise a ranking (Hand, 2009); and models are rarely reported in enough detail for a reader to judge what was measured (Mitchell et al., 2019). Two controls are missing almost everywhere: inputs that ought to produce no effect, and repeated runs of the same input that would establish how much agreement counts as agreement.

We recently applied both to one such model, CellGemma, in a controlled audit (Dong et al., 2026). Adding three unrelated negative-control genes and technical replicates — repeated runs of the same input with different random seeds — changed the verdict: the matched perturbation fell below the mean of the negative controls under each of three definitions of the truth, although no difference reached significance. In that genetic arm, 68–87% of the genes the model called down were already among the most highly expressed genes of the input it had been given, against a chance level of 5.5%; and the output decomposed into roughly four parts shared baseline, three parts input-specific and three parts non-reproducible. The model was not ignoring its input — it responded to it reproducibly — but the part of the response that was specific to the input did not correspond to the biology it was meant to predict.

That audit left two questions open. The first concerns the arm that matters for toxicology: the chemical arm was examined only in passing, on three per- and polyfluoroalkyl substances (PFAS) and two PPARα agonists at 10–20 µM. The second concerns training coverage. Whether a compound is represented in the corpus at all, and how often, is rarely reported for any perturbation model and, to our knowledge, has never been tested against the quality of the model’s output — even though it is the first thing a toxicologist would want to know about an unfamiliar compound.

We chose cadmium as the test case. It is a reproductive toxicant whose testicular actions are well described, including disruption of the blood–testis barrier and of Sertoli-cell cytoskeletal organization (Siu et al., 2009; Su et al., 2012; Bhardwaj et al., 2021), and — decisively for this design — we hold an independent ground truth for it: bulk RNA sequencing of primary rat Sertoli cells exposed to 3 µM CdCl₂ for 24 h, in three biological replicates against three vehicle controls. Cadmium is also a natural test of coverage. It is present in L1000 (Subramanian et al., 2017; Koleti et al., 2018), the corpus for which the model carries a dedicated l1000 head, but with three profiles only: one cell line, one concentration, and two time points. That head is not the one we used — the panel runs on the tahoe head, whose control profile is a Tahoe cell line (§2.1) — so coverage is a proxy for how often a compound appears in the training mixture, not a count specific to the corpus behind the decoder; we return to this with a second decoder in §3.3.

To separate the identity of the element from the chemistry of the salt, we built the panel around five divalent metal chlorides that share the SMILES (simplified molecular-input line-entry system) topology Cl[X]Cl. Tokenized with the model’s own tokenizer these are five tokens, identical except at position 3; the prompts differ by a single token. Around them we placed three unrelated organic compounds of comparable, moderate coverage, a vehicle, and a well-covered anchor, so that the panel spans four orders of magnitude in the number of L1000 profiles carrying each compound, which we use as a proxy for how often the model could have encountered it. Decision rules, negative controls, technical replicates and the minimum overlap required for the primary endpoint were fixed in a pre-registration document before any run was executed. That document also fixed the consequence of failure, and we record here that we did not follow it: it specified that failure of the separability criterion would be written up as a short communication, whereas this paper is written as a full article. The deviation is disclosed in §2.9 together with the eight amendments made after execution began.

Here we report four results. First, the chemical arm is reproducible and input-sensitive: runs of the same input agree far more than runs of different inputs. Second, that reproducibility is largely not a response to the input. Between 56 and 63% of every predicted down-regulated set — with one exception, discussed below — belongs to a fixed group of 1,000 genes carrying the most negative global shift in the decoder itself, which the model names whatever the prompt contains. Third, the remaining, input-specific component behaves as a category rather than as a prediction, and whether even that survives depends on the configuration: cadmium cannot be told apart from its vehicle or from two unrelated organic compounds under either decoder we tried, it is completely separated from the other metal salts under one decoder, and that separation disappears under a second. Fourth, the concentration token does not behave as a dose, and the endpoint the design was built on carries an interval 0.21 to 0.26 wide — wider than every difference it was meant to test. Taken together, these results suggest that the question is not whether the output varies with the input, nor even whether it is reproducible, but what fraction of the output is a response at all — and how much of what looks like a response depends on a setting rather than on the compound.

## 2. Materials and methods

### 2.1 Model and inference configuration

We studied CellGemma (google/cellgemma-e4b), a cell-perturbation foundation model released on 1 December 2026 under Apache 2.0 (Google DeepMind, 2026b). It couples a Gemma 4 E4B language-model backbone to a set of dataset-specific expression decoders, one per training corpus — an architecture that follows a broader move to model perturbation responses directly rather than by expression reconstruction alone (Norman et al., 2019; Replogle et al., 2022); the backbone is given a perturbation description together with a source expression profile and is asked to emit a ranked list of up- and down-regulated genes. We used the model as released, without fine-tuning, and did not modify the prompt template or the decoding parameters.

Runs were made on two environments. The primary panel, the concentration series and most of the 8,192-token replications were run on a single workstation (Intel i9-9900K, 64 GB RAM, NVIDIA RTX 2080 Ti with 11 GB). There the model was loaded in 4-bit NF4 with double quantization and bfloat16 compute, and the 3.03-billion-parameter per-layer embedding table was pinned to host memory with llm_int8_enable_fp32_cpu_offload=True and an explicit device map, which is the only configuration under which the model fits this GPU. Loading took 127–183 s and occupied 3.26 GiB; peak memory during generation was 9.14–9.16 GiB, and generation ran at 0.71–0.85 tokens s⁻¹. The k562 panel, four of the 8,192-token conditions and the bfloat16 replication were run on a cloud A100-PCIE-40GB, with the same quantization and sampling settings but the embedding table left on the device; the only material sent to that machine was the prompt text of §2.2, which is built from the model’s own released control files and contains no sequence data of ours. §2.8 reports what happens when one seed is run on both.

Quantization and sampling were identical on the two environments: 4-bit NF4, temperature 0.7 and do_sample=True as specified in the model card (Google DeepMind, 2026b). The model card recommends up to 8,192 new tokens; we generated **1,024** per run unless stated otherwise. This was a self-imposed budget, set by the throughput of an 11 GB GPU (about 22 min per run; 8,192 tokens would have taken roughly eight times as long), and not a property of the model. Because each gene call costs two tokens, a 1,024-token run yields at most 512 calls, and the power of the primary endpoint follows directly from this budget (§2.7).

A second decoder head was used for the control experiment of §3.3. k562 is one of the thirteen dataset-specific heads shipped with the model; its control profile in controls_sample.json is a K562 cell line, its mean-shift table is decoders/k562/mean_delta_global.json, and its vocabulary contains 18,238 genes against 19,720 for tahoe. Prompts are therefore shorter (12,637–12,725 characters against 12,853–12,866) but structurally identical: the same preamble, the same three perturbation fields and the same two ranked lists of 1,000 genes. Quantization, temperature, sampling, generation length and seeds were unchanged, and the seeds were drawn from a separate range so that no k562 run shares a seed with a tahoe run. Because the head and the control profile change together, the comparison cannot attribute an effect to either one alone; §4.6 states this limit.

### 2.2 Prompt construction

Prompts followed the official template verbatim. Each consists of a fixed preamble describing the task, the perturbation (for small molecules: Drug name:, Drug SMILES: and Concentration: X uM), a Source: sentence listing the 1,000 most highly expressed genes of a reference cell profile, a Mean Global prediction: sentence listing the 1,000 genes with the highest dataset-average predicted expression, and a Target: marker. For tahoe runs the reference profile and the dataset-average deltas were taken from the files distributed with the model (controls_sample.json and decoders/tahoe/mean_delta_global.json) and were identical across all 34 of them; only the perturbation block changed. k562 runs draw both lists from the K562 control profile and decoders/k562/mean_delta_global.json instead, so the two ranked lists differ between heads just as the vocabularies do (§2.1). Prompts were wrapped as <bos><|turn>user\n{prompt}<turn|>\n<|turn>model\n and tokenized with add_special_tokens=False, yielding 4,104–4,169 tokens on tahoe and 12,637–12,725 characters on k562.

We verified prompt fidelity against our earlier study by rebuilding two prompts from the compound table of Dong et al. (2026) and comparing them byte-for-byte with the strings generated by that study’s runner; both matched exactly (12,892 and 12,916 characters).

### 2.3 Input panel, SMILES provenance and tokenization

Thirteen inputs were used. Five are divalent metal chlorides sharing the SMILES topology Cl[X]Cl: cadmium chloride (PubChem CID 24947, Cl[Cd]Cl), cobalt(II) chloride (CID 24288, Cl[Co]Cl), manganese(II) chloride (CID 24480, Cl[Mn]Cl), nickel(II) chloride (CID 24385, Cl[Ni]Cl) and zinc chloride (CID 5727, Cl[Zn]Cl). Note that anhydrous manganese chloride is CID 24480; the name search returns the tetrahydrate (CID 26003), whose SMILES contains four waters and would have broken the isostructural panel. Three unrelated organic compounds (aspirin, CID 2244; metoprolol, CID 4171; caffeine, CID 2519), one vehicle, dimethyl sulfoxide (DMSO; CID 679), and one high-coverage anchor (dexamethasone, CID 5743) completed the panel, together with cadmium sulfate (CID 24962) and an ionic-notation variant of cadmium chloride.

SMILES were taken from the L1000 canonical_smiles field for compounds present in that corpus — i.e. the exact string the model’s training data contains — and from PubChem PUG REST otherwise. All eleven compounds were confirmed against PubChem on 2026-12-03: CIDs 24947 (CdCl₂), 24288 (CoCl₂), 24480 (MnCl₂), 24385 (NiCl₂), 5727 (ZnCl₂), 24962 (CdSO₄), 2244 (aspirin), 4171 (metoprolol), 2519 (caffeine), 679 (DMSO) and 5743 (dexamethasone). For cadmium chloride the two sources agree on Cl[Cd]Cl, and we used that string rather than a textbook ionic representation. The ionic variant [Cd+2].[Cl-].[Cl-] was run once as a representation-sensitivity check. Concentrations were 3 µM for all inputs except cobalt (10 µM, its L1000 concentration), and cadmium was additionally run at 10, 20 and 50 µM. SMILES were tokenized with the model’s own tokenizer: the five Cl[X]Cl salts each resolve to five tokens (Cl [ X ] Cl) differing only at position 3, whereas the ionic notation resolves to 10 tokens.

### 2.4 Training coverage

Coverage was computed from the L1000 metadata distributed as GSE92742 (Phase I, 473,647 profiles) and GSE70138 (Phase II, 118,050 profiles) (Subramanian et al., 2017). For each compound we report the **maximum** number of signatures associated with any single pert_id carrying that name; entries differing only in stereochemistry were not summed, since that would count the same compound several times. Cadmium chloride corresponds to pert_id BRD-K26756156 with three profiles (Tab. 1). Zinc, manganese and nickel chlorides have no entry in either phase.

**Tab. 1.**
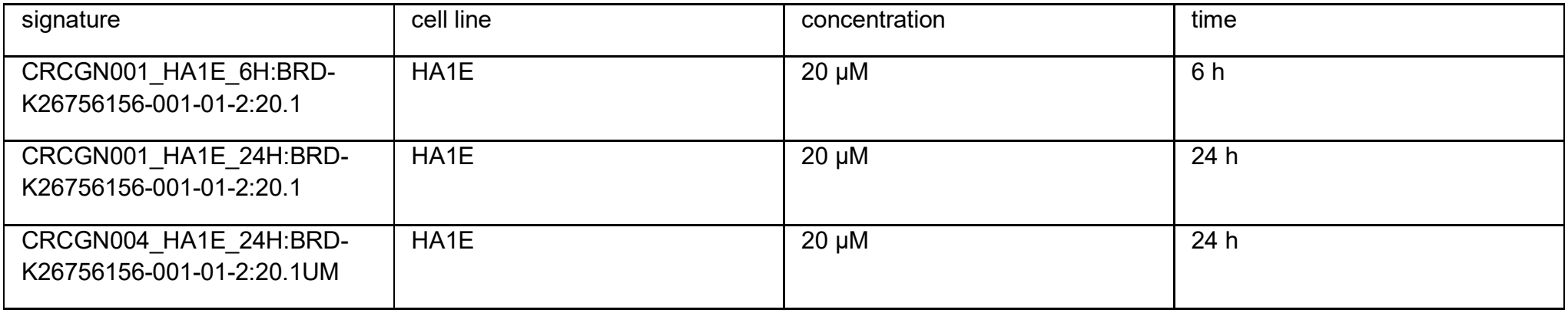
The three cadmium profiles in L1000.

### 2.5 Runs

Seventy-nine runs were performed and every one is listed in Tab. S8. Four counts recur in this paper and we fix them here so that they cannot be confused. **79** is the deposit: 34 1,024-token runs on tahoe, 20 on k562 and 25 at 8,192 tokens. **34** is the 1,024-token tahoe set, and **31** is that set minus the three bfloat16 replications — the runs that enter panel-level statistics. **21** is the main panel as designed and tabulated in Tab. S1; the ten further runs of round two raise it to **24** for the ten panel inputs. The primary panel accounts for 21: seventeen covering the thirteen panel inputs (one to three seeds each) and four additional cadmium runs at 10 and 50 µM, tabulated per run in Tab. S1. Ten further runs raise the four non-cadmium metals to three seeds each and nickel to five, at the same budget. Twenty runs apply the same panel to the k562 head (§2.1). Twenty-two runs repeat the panel at 8,192 tokens (Tab. S7), three of them on the second environment for the check of §2.8. Seeds were distinct within a condition and fixed in advance. Each run wrote its raw generation and a JSON record immediately on completion; no run failed.

### 2.6 Ground-truth transcriptome

The ground truth is bulk RNA sequencing of primary rat Sertoli cells exposed to 3 µM CdCl₂ for 24 h or to 0.9% NaCl vehicle, three biological replicates per group. Sertoli cells were isolated from 20-day-old Sprague-Dawley rats and cultured as described in the original study (Wang et al., 2023), under a protocol approved by the Laboratory Animal Ethics Committee of Nantong University (S20221015-1001); all animal work was performed in that study, and the transcriptome is reanalyzed here as a secondary analysis. Libraries were sequenced on an Illumina NovaSeq 6000 (paired-end, 150 bp) and deposited under BioProject PRJNA933082 (SRA study SRP421648; runs SRR23380323–SRR23380328).

Reads were quantified against the *Rattus norvegicus* Rnor_6.0 cDNA with kallisto 0.48.0 (72.0% pseudo-aligned, 52.6% uniquely); transcript counts were summed to gene level with the Ensembl transcript-to-gene map (23,750 genes). Differential expression used PyDESeq2 0.5.4 with a design of ∼group and a Wald test for CdCl₂ versus vehicle, at a false discovery rate (FDR) below 0.05 and |log₂FC| ≥ 1, yielding 4,656 genes (2,812 up, 1,844 down). Rat symbols were mapped to human symbols with a one-to-one orthologue table (16,912 pairs), giving 3,782 testable genes; 874 had no unambiguous human orthologue and were excluded. Our recomputation agrees with the original study in part. Of the nine genes that study checked by qPCR, five reproduce the same direction (Fscn3, Eps8, Spire2, Daam2 and Map6). Three — Mapk1, Mapk3 and Mapk14 — were reported as unchanged there and are significant here, with |log₂FC| between 0.85 and 1.22 and q below 10⁻⁵⁴. One, Akap14, is not detected in our quantification. The gene count also differs from the published one (4,861) by 4.2%. Every one of these differences is consistent with a change of quantification pipeline, and we make no claim about which analysis is correct: the transcriptome enters this paper as an external reference against which the model is scored, not as a re-analysis of the original study. The full gene-by-gene check ships with the archive (data/truth/provenance_check.json).

### 2.7 Metrics

Gene calls were parsed from the generated text by taking the first 512 whitespace-separated tokens and retaining those beginning with + or -. Because each call costs two model tokens, 1,024 generated tokens allow at most 512 calls; runs that emit their end token early return fewer, and the observed counts are 435 to 512 calls, or 426 to 508 distinct genes after duplicates are removed. The truncation therefore captures the entire output rather than a window of it, and the budget is a ceiling rather than a fixed yield.

Agreement between two predicted sets was measured as the Jaccard index of their down-sets. Reproducibility was the mean pairwise Jaccard among seeds of the same input; separability compared that value with the largest between-input Jaccard. Three reference lists were scored for every run, each as the fraction of the predicted down-set that the list contains. The first is the Source: top-1,000, against a chance expectation of 1,000/19,720 = 5.1%. The second is the prompt’s Mean Global prediction: top-1,000. The third is the decoder’s own down-prior: the 1,000 genes with the most negative entry in that decoder’s mean_delta_global table, which the decoder predicts to fall irrespective of the input; its chance expectation is 5.1% under tahoe and 5.5% under k562, whose vocabulary is smaller.

The output was decomposed into shared, input-specific and non-reproducible components under an equal-set-size model, f = 2J/(1+J), applied to the mean within-input and the mean between-input Jaccard, following Dong et al. (2026).

The area under the receiver-operating-characteristic curve (AUC) was computed against the ground truth using the rank-weighted score of Dong et al. (2026): the *i*-th up-regulated gene contributes n_up − i, the *i*-th down-regulated gene −(n_down − i), and the sign of the truth’s log₂ fold change provides the label. Confidence intervals came from 2,000 bootstrap resamples of the gene pairs, computed for every run without any overlap threshold so that no run is left without an interval.

Group comparisons used exact permutation tests rather than parametric tests, because the groups are small and unbalanced. The statistic was the difference in group means of the endpoint. Under tahoe the three 3 µM cadmium seeds were compared with the fourteen non-cadmium metal runs (three each of Co, Mn and Zn, five of Ni), giving 680 distinct assignments; under k562 the corresponding counts were three and twelve, giving 455. The reported *P* is one-sided and equals the fraction of assignments whose statistic reaches the observed value; when every member of one group exceeds every member of the other, that fraction is the reciprocal of the number of assignments, which is the smallest value the design can produce. The pre-registered primary endpoint required at least 100 overlapping genes; observed overlap was 79–127. That ceiling is a consequence of the 1,024-token budget: 512 calls against a 3,782-gene truth set gives an expected overlap of about 98, so the endpoint could only just be reached. The model card’s recommended budget of 8,192 tokens would allow 4,096 calls and an expected overlap near 786; we did not evaluate the primary endpoint at that budget; Amendment 7 reports exploratory 8,192-token runs, given in §3.3 and used to re-adjudicate no hypothesis.

The shared core was defined by stratifying the down-sets of the ten chemically distinct inputs by the number of inputs sharing each gene, with random sets of matched size as a null (200 simulations). Core gene sets were tested for Gene Ontology (GO) biological-process enrichment by one-sided hypergeometric test with Benjamini–Hochberg correction, against the 17,007 vocabulary genes carrying a biological-process (BP) annotation, restricting terms to 5–500 genes. Annotations were goa_human.gaf and go-basic.obo, both retrieved on 2026-12-03.

### 2.8 Reproducibility across environments

The deposited raw generations are specific to the environment that produced them. We repeated three runs — the vehicle (seed 729202) and cobalt (729302) and zinc (729402) at 8,192 tokens — on a second environment differing in graphics card (A100 versus RTX 2080 Ti), torch (2.8.0 versus 2.7.1), transformers (5.26.0 versus 5.25.0) and device placement of the per-layer embedding table (GPU versus host). The generated token sequence differed from the second position onwards, with only 0.7% of positions identical. Agreement at the level we analyse was uneven across the three pairs. The vehicle gave a down-set Jaccard of 0.786 — higher than the 0.657 separating two different seeds on the same environment — and an endpoint differing by 0.001 (0.582 against 0.581). Cobalt gave 0.598 and a difference of 0.025. Zinc gave 0.151 and a difference of 0.067; that pair is not a fair test of the environment, because the local run stopped on its own end token after 1,165 tokens against 8,192 for the cloud run, so it named a third as many truth genes (101 against 465).

We therefore treat the aggregate statistics as reproducible when the two runs generate comparable output, and the exact token sequences as not reproducible at all. No claim in this paper depends on byte-level agreement between runs, and we do not use the zinc pair as evidence in either direction.

### 2.9 Pre-registration, amendments and availability

Hypotheses, decision thresholds, negative controls, technical-replicate structure and the minimum-overlap rule were fixed in a written pre-registration before any run was executed. **We did not follow it in one respect.** The document specified that failure of the separability criterion would be written up as a short communication; that criterion failed (§3.3, §4.4), and this is instead a full article. The reasons were that the failure was informative rather than terminal — the model does carry an input-specific component, and establishing what that component is required more than a short report — but the deviation is a deviation, it was taken after the result was known, and we record it here rather than presenting the paper as the pre-registered study. Eight amendments were issued; none changed a threshold after the results were seen, and Amendment 7 is explicitly exploratory. Two (Amendments 3 and 5) record limitations discovered only when the data were in hand — that a 1,024-token generation contains at most 512 gene calls, not 1,024, and that the decomposition had initially been computed from the maximum rather than the mean between-input similarity — and both are reported with the corrected values. Amendment 1 changed a control before any run (adding a well-covered metal analogue); Amendment 4 added the concentration series and is labeled exploratory throughout; Amendment 7 records that our 1,024-token budget, not the model, set the power of the primary endpoint, and adds 22 exploratory 8,192-token runs as a check of whether the endpoint depends on the output budget (Tab. S7); Amendment 8 adds a bfloat16 replication of three inputs.

All raw generations, scripts and derived tables will be deposited on Zenodo, and the analysis is reproducible from the archived inputs and the released model weights.

## 3. Results

### 3.1 An isostructural panel that separates element identity from chemical class

We assembled thirteen inputs for the chemical arm of CellGemma. Five are divalent metal chlorides that share the SMILES topology Cl[X]Cl and differ only in the element symbol: CdCl₂, CoCl₂, MnCl₂, NiCl₂ and ZnCl₂. Tokenized with the model’s own tokenizer, each is exactly five tokens (Cl [ X ] Cl), and the five prompts differ **only at position 3** (Fig. 1a). Any difference in output between these five inputs is therefore attributable to a single token, and not to molecular size, charge, or scaffold.

**Fig. 1.**
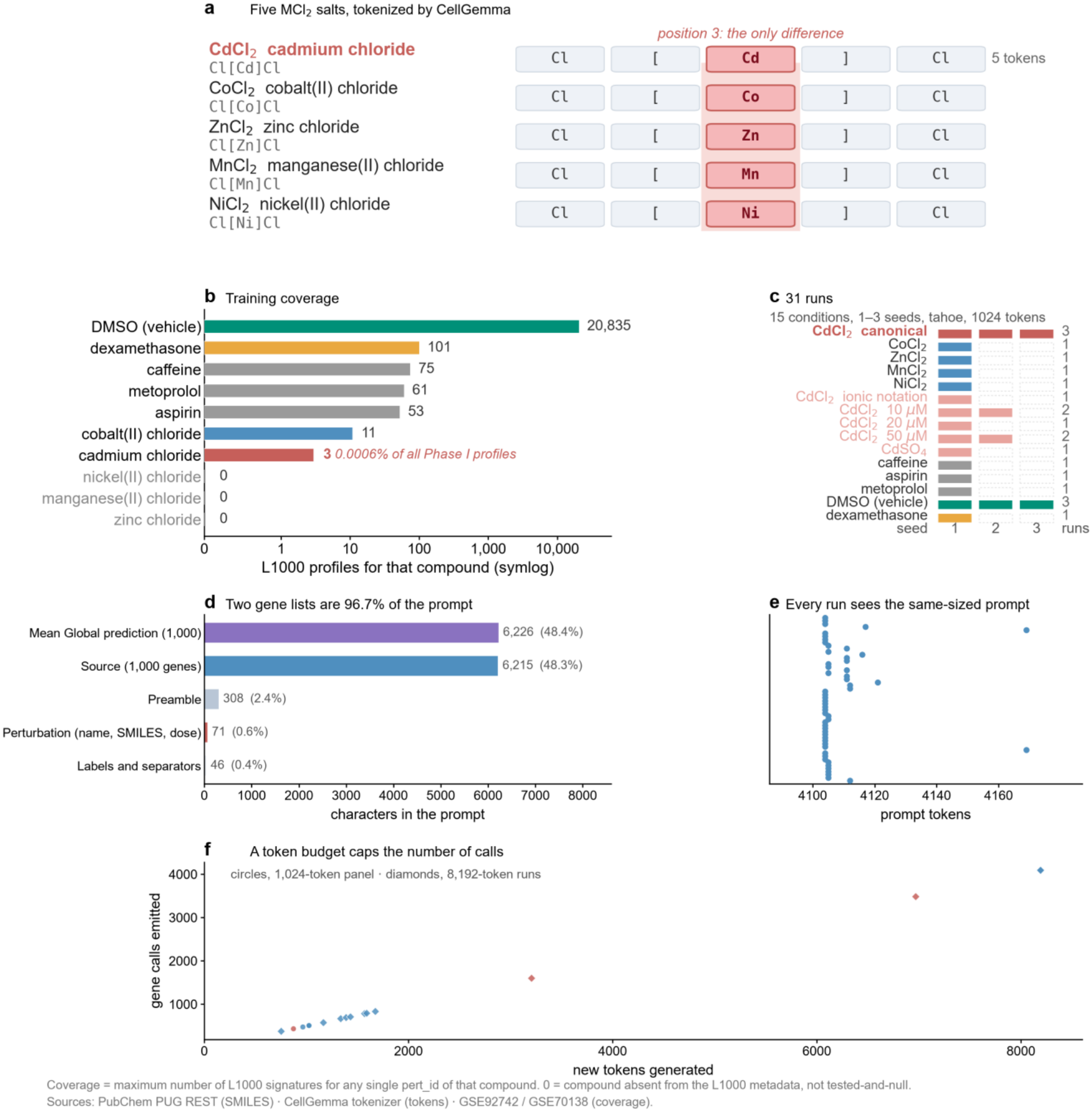
An isostructural metal panel spanning four orders of magnitude in training coverage. **(a)** Five divalent metal chlorides share the SMILES topology Cl[X]Cl. Tokenized with the CellGemma tokenizer, each is exactly five tokens (Cl [ X ] Cl), and the five inputs differ **only at position 3** (highlighted). Any difference in model output between these inputs is therefore attributable to the identity of a single token. **(b)** Number of L1000 profiles available for each compound (symlog scale). Cadmium chloride — the perturbation of interest — is represented by **three** profiles, all in a single cell line (HA1E) at a single dose (20 µM), i.e. **0.0006%** of the 473,647 Phase I profiles. Cobalt(II) chloride, the closest **well-covered analogue within the same chemical class**, has 11 profiles across eight cell lines and belongs to the touchstone set. Zinc, manganese and nickel chlorides are **absent** from the L1000 metadata; their zero bars therefore mean “not present”, not “tested and null”. **(c)** The 21 main-panel runs reported in this study: 15 conditions (the thirteen panel inputs plus cadmium at 10 and 50 µM), one to three random seeds each (21 runs in total); tahoe decoder, temperature 0.7, 1,024 generated tokens. Filled squares mark executed runs, dashed outlines mark unused seeds. **(d)** Composition of the prompt sent to the model, in characters: two ranked gene lists (the Source: cell and the dataset-wide mean-shift prediction) carry 96.7% of it, while the perturbation itself — name, SMILES and concentration — is 0.6%. **(e)** Prompt length across the 21 main-panel runs, in tokens. All prompts fall within 4,104–4,169 tokens, a spread of 1.6%, so no run differs from another in how much context it was given. **(f)** Gene calls emitted against new tokens generated, for two subsets of the 79-run deposit (§2.5): the 21 main-panel runs (circles, 1,024 tokens, at most 512 calls each) and the 22 exploratory 8,192-token runs (diamonds). The 20 k562 runs and the three bfloat16 replications are omitted because their vocabulary or precision differs. Two tokens are consumed per call, so the token budget sets a hard ceiling on how many genes a run can name. *Coverage is defined as the maximum number of signatures associated with any single ‘pert_id’ carrying that compound name; entries differing only in stereochemistry are not summed. Sources: PubChem PUG REST (SMILES), CellGemma tokenizer (tokenization), GSE92742/GSE70138 (coverage)*.

The panel spans four orders of magnitude in what the model could have learned about each compound. Querying the L1000 metadata — the corpus for which the model ships a dedicated l1000 head, though not the head we used (§2.1) — cadmium chloride is present, but with **three profiles only** (pert_id BRD-K26756156): all in a single near-haploid cell line (HA1E), at a single concentration (20 µM), and not part of the touchstone set. That is 0.0006% of the 473,647 Phase I profiles. Cobalt(II) chloride, the closest well-covered analogue within the same chemical class, has 11 profiles across eight cell lines and is a touchstone compound. Zinc, manganese and nickel chlorides are absent from L1000 altogether (Fig. 1b).

The remaining inputs are three unrelated organic compounds of comparable, moderate coverage (aspirin, 53 profiles; metoprolol, 61; caffeine, 75), one vehicle (DMSO, 20,835 profiles), and one high-coverage anchor (dexamethasone, 101 profiles in its largest single record). The cell lines, doses and times of the three cadmium profiles are given in the Methods.

Seventeen runs covered these thirteen inputs (one to three seeds each). Four additional runs probed cadmium at 10 and 50 µM; together with the three 3 µM seeds and a 20 µM run this gave a four-point concentration series, 3 / 10 / 20 / 50 µM (Fig. 1c). All 21 main-panel runs used the tahoe decoder, temperature 0.7 and a 1,024-token budget, which allows at most 512 gene calls; one run terminated early, so the panel as a whole generated 21,351 tokens rather than 21 × 1,024 (Methods, Tab. S1). Because two model tokens are consumed per call, the token budget sets a hard ceiling on how many genes a run can name (Fig. 1f); every prompt in the panel falls within a 1.6% length band (Fig. 1e), and two ranked gene lists make up 96.8% of each (Fig. 1d). Judgement rules, negative controls and the minimum-overlap requirement were fixed in a pre-registration document before any run was executed; departures are recorded as amendments in the Supplement.

### 3.2 The chemical arm is reproducible and input-sensitive

Across the three cadmium seeds (3 µM), the predicted down-sets agreed with a mean pairwise Jaccard of **0.657**, well above the 0.45 floor fixed in advance, and higher than the 0.556 we previously measured for the chemical arm of the same model on a PFAS/fibrate panel (Dong et al., 2026). Outputs are therefore not dominated by sampling noise.

The same decomposition, applied to Dong et al. (2026), splits the predicted down-set into a shared baseline, an input-specific component and a non-reproducible component (f = 2J/(1+J); Methods). Using the **mean** pairwise Jaccard across the ten chemically distinct inputs (45 pairs, 0.215) — the convention used by Dong et al. (2026) — gives **35.4% shared baseline, 43.9% input-specific and 20.7% non-reproducible** for this panel, against 37.0 / 34.5 / 28.5 for Dong et al. (2026) (Fig. 2b). The structure is essentially the same, and the input-specific component is, if anything, larger.

**Fig. 2.**
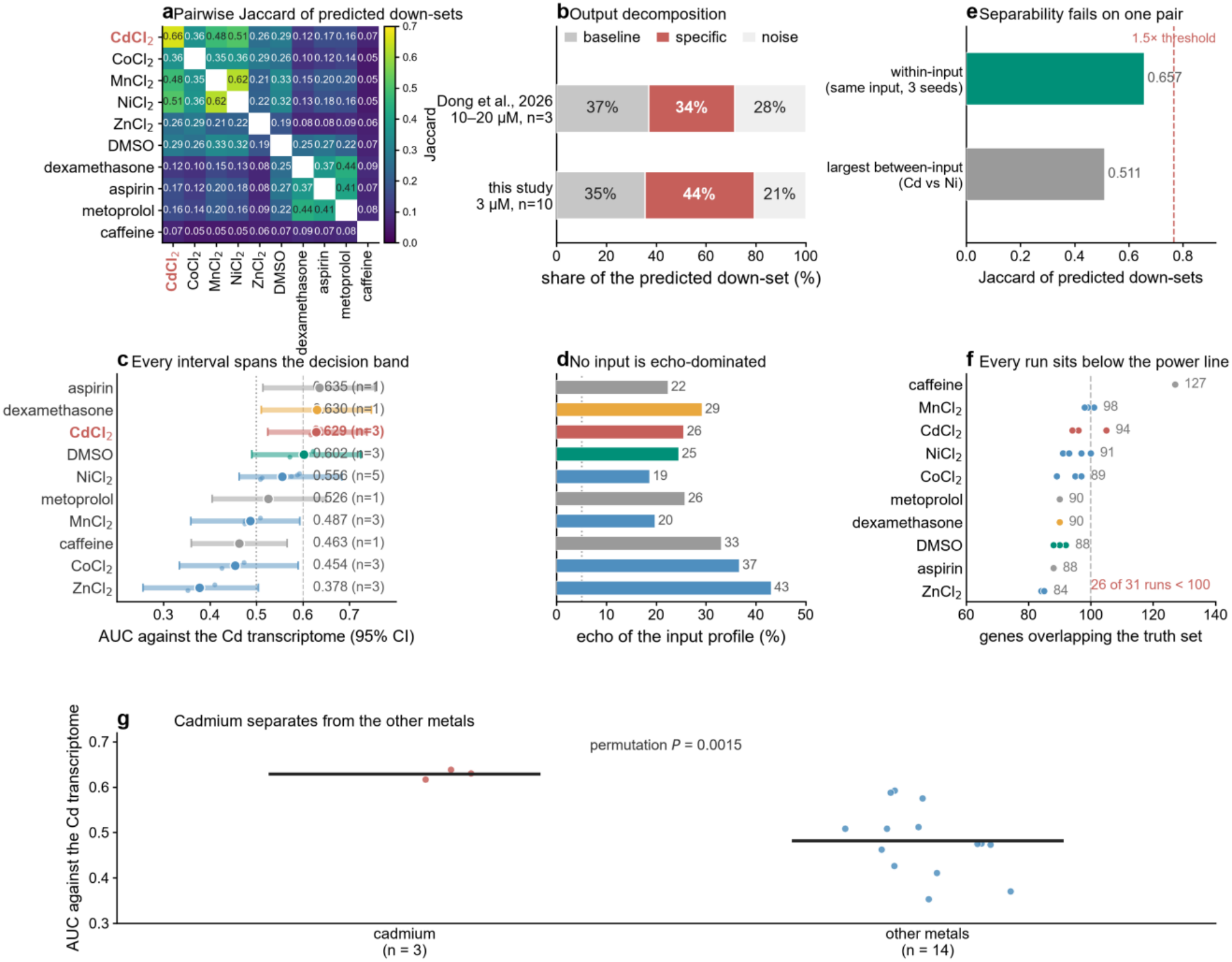
The model is sensitive to its input, but most of that sensitivity is the decoder’s prior. **(a)** Pairwise Jaccard similarity of the predicted down-sets for the ten chemically distinct inputs (CdCl₂, CoCl₂, MnCl₂, NiCl₂, ZnCl₂, DMSO, dexamethasone, aspirin, metoprolol, caffeine), one representative run per input. Replicates exist for all five metal salts (three seeds each, five for NiCl₂) and for DMSO (three seeds); the remaining four organics have one seed each. The diagonal cell for CdCl₂ (0.66) is the intra-input similarity across its three technical replicates; single-seed inputs have no diagonal. The five MCl₂ salts share the SMILES topology Cl[X]Cl and differ by one token. **(b)** Decomposition of the predicted down-set into shared baseline, input-specific and non-reproducible components, computed as f = 2J/(1+J) from the mean within-input and between-input Jaccard. Dong et al. (2026) (10–20 µM, three compounds) and this study (3 µM, ten inputs) give the same structure; the input-specific component is, if anything, larger here (43.9% vs 34.5%). **(c)** AUC of each input against the independent Cd-exposed rat Sertoli-cell transcriptome (4,656 DEGs, 3,782 mapped to human symbols), with the 95% bootstrap interval. The bar is the 95% interval of that input’s median-AUC run and the small dots are the individual seeds; the large marker is the mean (n = 3 for CdCl₂, CoCl₂, MnCl₂, ZnCl₂ and DMSO, n = 5 for NiCl₂, n = 1 for the remaining inputs). Intervals span 0.21–0.26 and every one crosses both the chance line (dotted, 0.5) and the pre-registered 0.60 support threshold (dashed). Overlap between predicted and truth gene sets was 79–127 genes per run; 26 of the 31 runs fell below the pre-registered 100-gene power requirement for the primary endpoint, so the values are descriptive. **(d)** Echo of the input expression profile: the fraction of the predicted down-set that is already among the 1,000 most highly expressed genes of the Source: profile, in the same row order as (c); values are means over the same seeds as in (c). Dotted line, chance (5.1%). No input exceeds 43%, so the chemical arm is not echo-dominated; the range across inputs is 19–42%. **(e)** The pre-registered separability criterion: the mean Jaccard among runs of the same input (0.657, three cadmium seeds) had to exceed the largest between-input value by 1.5-fold (dashed line, 0.767). It reached only 1.29-fold, so the criterion failed. **(f)** Genes overlapping the ground truth for each of the 31 runs (one point per run; the number at the right is the lowest run of that input). Dashed line, the 100-gene overlap required for a powered primary endpoint; 26 of 31 runs fall below it. **(g)** Every run in the panel, split into cadmium-containing inputs (n = 3, the three 3 µM seeds) and the fourteen non-cadmium metal runs (n = 14: three each of CoCl₂, MnCl₂ and ZnCl₂, and five of NiCl₂). Horizontal bars are group means. The separation is complete — every cadmium run exceeds every non-cadmium metal — with an exact permutation test over 680 label assignments giving *P* = 0.0015.

The predicted down-sets were also not dominated by recapitulating the Source: expression profile: only **25.7%** of the down-regulated genes came from the top-1,000 genes of the input profile, against a chance expectation of 5.1%. Across the ten distinct inputs the same fraction ranged from 19% to 42%, and no input exceeded 50% (Fig. 2d and Methods). This is the characteristic signature of the chemical arm rather than the gene arm, where the same diagnostic reaches 68–87% (Dong et al., 2026).

Reproducibility and input sensitivity are therefore both present. What is absent is **separability**. The pre-registered criterion required the within-input agreement to exceed the largest between-input agreement by 1.5-fold. The largest between-input value was CdCl₂ versus NiCl₂ at **0.511**, giving a ratio of **1.29**, and the criterion failed (Fig. 2a and Fig. 2e). We note explicitly that this failure is carried by that single pair: the mean-based ratio is 3.05 and would have passed. The criterion was written in terms of the maximum, and we report it as it was written.

### 3.3 What the input-specific component carries depends on the decoder

We next asked what the input-specific component carries, using a ground truth the model could not have seen: primary rat Sertoli cells exposed to 3 µM CdCl₂ for 24 h versus vehicle, three biological replicates each (4,656 differentially expressed genes at FDR < 0.05 and |log₂FC| ≥ 1; 3,782 mapped to human symbols).

Cadmium’s output scored **0.629** on the rank-weighted endpoint against this truth (individual seeds 0.617, 0.630 and 0.639). Point estimates alone cannot adjudicate this comparison, because every 1,024-token run carries a 95% interval **0.21 to 0.26 wide** (Fig. 2c and Tab. S1): cadmium’s three seeds span [0.500, 0.723], [0.524, 0.737] and [0.530, 0.744]. We therefore report every comparison as a difference with its interval, and we ask where the intervals separate rather than where the means fall.

Under the decoder we used for the panel, they separate in one place and nowhere else. Against the vehicle and the two unrelated compounds the intervals nest almost completely: cadmium is 0.027 above DMSO with 94% of the smaller interval overlapping, and 0.007 below aspirin and 0.002 below dexamethasone at 100% overlap (Fig. 2e). Against the other metal chlorides they separate — cadmium versus nickel 0.073 (75% overlap), versus manganese 0.142 (32%), versus cobalt 0.175 (31%), versus zinc 0.251 (0%) — and the ranking is complete rather than marginal: **all three cadmium seeds scored above all fourteen non-cadmium metal runs** (0.617–0.639 against 0.353–0.593), an exact permutation test over the 680 possible assignments giving *P* = 0.0015 (Fig. 2g), the smallest value this design can produce.

Read together, the two results would describe a model that has learned a class boundary rather than a transcriptional response. It has not learned what cadmium does to a cell: it cannot separate cadmium from the liquid it was dissolved in. Under this decoder it does appear to have learned that cadmium is a metal salt, and that metal salts are answered differently from organic compounds. The distinction would matter for how the model could be used. A class-level response would be a real capability and could support triage — this is a metal, not an organic — but it would carry no information about which genes cadmium changes, which is what a toxicogenomic prediction is supposed to supply. Whether even this survives is the subject of the next paragraph. Caffeine is the instructive exception at the other end: it is the one input whose output is not dominated by the decoder’s prior (§3.4), and it is also the input that scores lowest against the cadmium truth (0.463), as a class-level account would predict.

We tested that reading by changing the decoder, and it did not survive. Every run above carries the tahoe head, which is the head the model card pairs with the Tahoe cell line. We repeated the same panel under a second head, k562, whose control profile is a K562 cell line — itself an L1000 cell line, so that the coverage axis and the decoder corpus finally refer to the same resource. Under k562 cadmium spans 0.464 to 0.653 across three seeds, a range 8.7 times wider than under tahoe, and manganese produces a run at 0.643 that exceeds two of the three cadmium runs. Complete separation no longer holds (margin −0.180), and the exact permutation test gives *P* = 0.055 against 455 assignments. Under tahoe the corresponding values were a margin of +0.024 and *P* = 0.0015 over 680 assignments, with nickel supplemented to five seeds to test the thinness of that margin; the five nickel runs ranged 0.509 to 0.593 and none crossed cadmium’s lowest value of 0.617.

Two things follow, and we state them separately because they point in opposite directions. The *coverage* argument is robust: under either head the number of L1000 profiles available for a compound fails to predict its score — the vehicle, with 20,835 profiles, scored 0.470 across three k562 seeds (range 0.438–0.486), no better than nickel, which has none. Cadmium’s own mean rises above the vehicle under k562 (0.572 against 0.470), more than it does under tahoe, but the two ranges overlap: cadmium’s lowest seed (0.464) falls below the vehicle’s highest (0.486). Neither decoder gives a cadmium score that is reliably above the liquid it was dissolved in. The *separation* argument is not robust: it is a property of one decoder paired with one control cell line, and since our second head changes both at once, we cannot say which of the two is responsible.

We note the alternative we cannot exclude. The Drug name: field carries the string “cadmium”, and a language model may associate the word with heavy-metal stress without any transcriptional reasoning. Separating category learning from keyword association would need a controlled rename — the same SMILES under a neutral name — which we did not run.

The pre-registered primary endpoint required at least 100 overlapping genes and an AUC exceeding **all** control inputs. Observed overlap was 79–127 genes per run — the three cadmium seeds gave 96, 94 and 105, of which the lowest was used — with 26 of the 31 runs below the 100-gene line (Fig. 2f). The endpoint was therefore recorded as **underpowered and not evaluated** rather than as positive or negative. The second clause of the rule is independent of power and now reads differently from the way we first wrote it: cadmium does exceed every *metal* control, and fails to exceed the vehicle, aspirin and dexamethasone.

The same pattern holds for the one input that carries a textbook expectation. Cobalt chloride is a canonical hypoxia mimetic, and we pre-registered a 15-gene hypoxia-inducible factor 1 (HIF-1) target set with a threshold of four hits. Cobalt produced **two**, i.e. no evidence of the expected program. This result is reported with an explicit caveat: cobalt stabilizes HIF-1α in vitro typically at 100–300 µM, whereas both the L1000 training data and our run used 10 µM. We therefore claim only that **at the training concentration** the program is absent, not that the model cannot represent metal biology.

Finally, we asked whether these values depend on the output budget (Amendment 7). The 1,024-token runs asked for at most 512 calls, whereas the model card recommends up to 8,192 tokens, so we repeated the panel at 8,192 and added two further seeds to each of six conditions (Tab. S7). Output length at this budget depends on the condition: fourteen of the twenty-two runs reached the 8,192 cap, while cobalt stopped early on all three seeds (1,333, 1,589 and 1,675 tokens), manganese on two of three (1,387 and 1,431) and cadmium on two of three (3,203 and 6,969); metoprolol stopped at 751. Changes in the endpoint were small. Taking a 0.005 tolerance on the difference of condition means, four inputs rose (caffeine +0.049, manganese +0.077, nickel +0.048, zinc +0.124), five fell (cadmium −0.024, vehicle −0.018, dexamethasone −0.060, cobalt −0.009, metoprolol −0.007) and one was unchanged (aspirin −0.001); the tolerance is stated because a 0.001 change carries no meaning at this scale. The change was regressive: the zero-coverage salts moved most and upwards, and the spread across condition means compressed from 0.265 to 0.170 (0.203 across individual runs).

With three seeds at this budget we can separate the two things that changed. Between-seed variation is modest and condition-dependent: cadmium spans 0.597 to 0.618, the vehicle 0.582 to 0.586, nickel 0.557 to 0.565, manganese 0.535 to 0.569, zinc 0.482 to 0.510 and cobalt 0.432 to 0.489. The widest of these, cobalt’s 0.057, is of the same order as the differences between conditions, which sets the scale against which anything below must be read.

Second, and contrary to what we expected when we began this analysis, raising the budget does not reproduce the collapse that the decoder change produced: under tahoe the separation between cadmium and the other metals compresses but does not disappear. Group means move towards each other, from a gap of 0.171 at 1,024 tokens to 0.087 at 8,192, because the metal controls rise (0.458 to 0.518) while cadmium falls only slightly (0.629 to 0.604). But the ordering never inverts: **all three cadmium runs remain above all twelve non-cadmium metal runs** (minimum 0.597 against a maximum of 0.569), and an exact permutation test over the four hundred and fifty-five possible assignments gives *P* = 0.002, the smallest value attainable with this design. Eight times the output budget therefore buys convergence, not the disappearance of the effect: short outputs leave the controls underpowered, and giving them room raises them towards the target without ever passing it.

Against the organic controls the pattern is different and unchanged: at 8,192 tokens cadmium scores 0.604 against the vehicle’s 0.584, a gap of 0.020, and below aspirin’s 0.634. The budget does not help the model tell cadmium from the liquid it was dissolved in. These replications are exploratory and re-adjudicate no pre-registered hypothesis; the six panel conditions now carry three seeds each at this budget, and caffeine, metoprolol, aspirin and dexamethasone one.

Finally, we asked whether these values depend on numerical precision (Amendment 8). All main-panel runs used 4-bit NF4 inference. We repeated cadmium, the vehicle and aspirin in bfloat16 on an A100, with byte-identical prompts, the same seeds and a tokenizer that produced identical prompt lengths: cadmium scored **0.576**, the vehicle **0.630** and aspirin **0.655**. The gap between target and vehicle therefore reversed — cadmium was 0.027 above the vehicle in 4-bit and 0.054 below it in bfloat16 — and both bfloat16 values fall outside their 4-bit replicate ranges (cadmium 0.617–0.639, vehicle 0.572–0.622). With a single run per precision we cannot separate a precision effect from sampling variation, and we claim neither. What the comparison does establish is a scale: changing numerical precision alone moves this endpoint by 0.02–0.05, which is larger than the 0.027 target–vehicle gap this paper set out to interpret, and larger than every between-compound difference in the organic panel. A difference of that size in a single run cannot be read as evidence of target-specific transfer, in this model or in any other evaluated the same way.

### 3.4 The reproducible part of the response is the decoder’s prior, not a learned programme

A shared baseline of 35% raises the question of what it consists of. We stratified the down-sets of the ten distinct inputs by how many inputs share each gene (Fig. 3a), and asked which genes make up the resulting core (Fig. 3e) and how much of it each input contributes (Fig. 3f). The ten inputs mention 1,013 distinct genes in total, and the number shared by at least *k* inputs falls steeply: **507** genes appear in at least two inputs, **100** in at least six, **29** in at least eight, and only **5** in all ten. Sets of the same sizes drawn at random from the 19,720-gene vocabulary share **zero** genes in all ten (200 simulations).

**Fig. 3.**
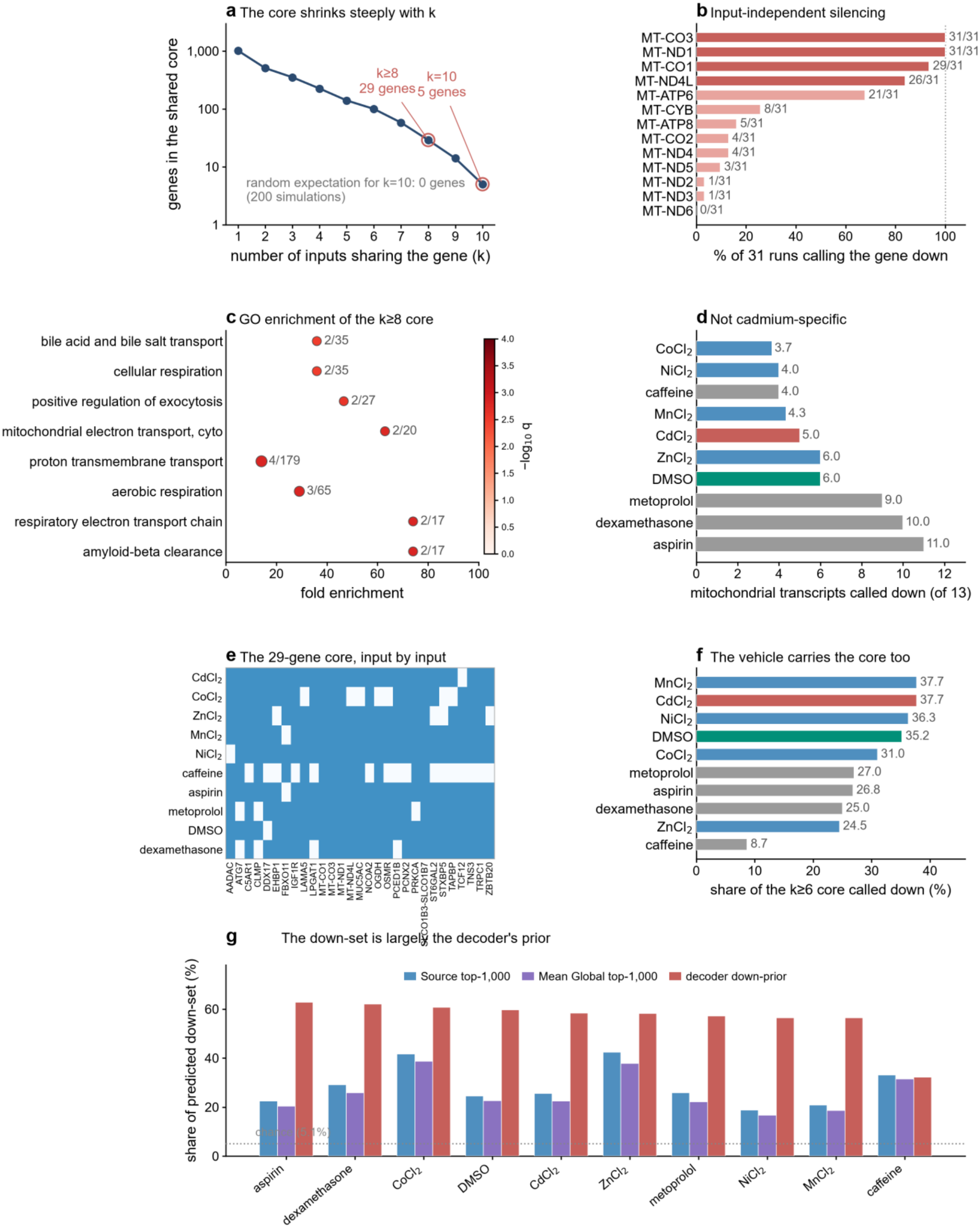
The reproducible part of the shared response is the decoder’s prior, not a learned programme. **(a)** Number of genes shared by at least k of the ten distinct inputs. The strict intersection (k=10) contains 5 genes; the k≥8 core contains 29. Random sets of the same sizes share 0 genes (200 simulations). Note the log scale. **(b)** Frequency with which each of the 13 mitochondrially encoded transcripts is called down, across all 31 runs (24 panel runs + 7 dose runs). MT-CO3 and MT-ND1 are called down in every run. **(c)** GO biological-process enrichment of the k≥8 core (29 genes; 27 annotated), hypergeometric test with Benjamini–Hochberg correction, background = the 19,720-gene vocabulary restricted to 17,007 annotated genes, terms limited to 5–500 genes. Dot size, overlap; colour, −log₁₀ q. Five of the eight terms shown are mitochondrial/respiratory; all twelve significant terms, including the six not plotted, are given in Tab. S3. **(d)** Number of the 13 mitochondrial transcripts called down, per input, mean over n = 1–5 seeds. The signal is not cadmium-specific: the vehicle DMSO (6.0) matches CdCl₂ (5.0), and unrelated compounds exceed it (aspirin 11.0, dexamethasone 10.0). **(e)** The 29 genes of the k≥8 core, input by input; filled cells mark genes called down. Nine of the ten inputs carry a majority of the core; caffeine, whose output is the one not dominated by the prior (§3.4), carries only a small part of it (Fig. 3f). **(f)** Share of the 100-gene k≥6 core that each input calls down. The vehicle DMSO (35.2%) carries the core as strongly as CdCl₂ (37.7%), and caffeine is the outlier at 8.7%. **(g)** Share of each input’s predicted down-set that falls in three reference lists: the Source: profile’s top-1,000 genes, the prompt’s Mean Global prediction: top-1,000, and the decoder’s own down-prior — the 1,000 genes with the most negative global mean shift. The decoder prior dominates every bar except caffeine’s, at 32% against a median of 58.3% across the ten inputs. Dotted line, chance (5.1%).

The obvious reading — that the model has recovered a common biological response — does not survive contact with the prompt. Two ranked lists of 1,000 genes are supplied in every prompt, and a third list is built into the decoder: the 1,000 genes with the most negative global mean shift, which the decoder predicts to fall irrespective of the input. We measured how much of each predicted down-set falls into each of the three lists (Fig. 3g). The Source: profile accounts for 19–42% (median 26%) and the prompt’s mean-shift list for 17–39% (median 23%), but the decoder’s own down-prior accounts for a **median of 58.3%**, and 56–63% for every input in the panel except caffeine, which sits at 32% and is the one input whose output is not dominated by the prior. Against a chance level of 5.1%, the prior is enriched eleven-fold. The core is not distributed evenly across the three: 13 of its 29 genes come from the Source: top-1,000 (8.8-fold, *P* = 4.3 × 10⁻¹⁰), 11 from the prompt’s mean-shift list (7.5-fold, *P* = 8.0 × 10⁻⁸), and **24 from the decoder’s down-prior (16.3-fold, *P* = 6.0 × 10⁻²⁷)**.

The mitochondrial content of the core, which we had taken as the most striking positive result, follows the same route: mitochondrially encoded transcripts are called down at high frequency (Fig. 3b), and the k>=8 core is enriched for respiratory terms (Fig. 3c), but these are properties of the prior. That enrichment is the answer to the question posed at the start of this section. The reproducible part of the response is largely the decoder’s fixed prior, restated for every input, with the input-specific component layered thinly on top. Three consequences follow. First, the shared core cannot be read as evidence that the model has learned a common toxicological programme; a prior reproduces perfectly by construction. Second, the core’s mitochondrial content is a property of the prior rather than a finding about cadmium, which is why the vehicle carries it as strongly (Fig. 3d). Third, any evaluation that scores only the predicted set against a truth set will register this prior as signal, because the prior is not random with respect to real biology: it was fitted on the same corpus the model was trained on.

The prior is not a property of one decoder. Repeating the eight-input panel under the k562 head raises the share of each predicted down-set drawn from that head’s own down-prior to a median of 76.0% (range 62.1– 88.5%, against a chance level of 5.5%), and the share drawn from the Source: list rises from 19–42% under tahoe to 72–94%. Whatever else changes between the two decoders, the model’s habit of restating fixed lists does not. Contrast this with the target-versus-control separation of §3.3, which vanished under the same change: in the two decoders we tested, the echo held and the separation did not.

The within-input reproducibility reported in §3.2 (Jaccard 0.657) is therefore unsurprising and uninformative about validity. Two runs of the same input agree largely because both restate the same prior.

### 3.5 The concentration token does not act as a dose

Because the training dose for cadmium (20 µM) differs from the dose at which our ground truth was generated (3 µM), we ran cadmium at 10, 20 and 50 µM in addition to the three 3 µM seeds (Fig. 4). All four concentrations are within a range that is plausible for the compound; 50 µM is 2.5-fold above the highest concentration present in L1000.

**Fig. 4.**
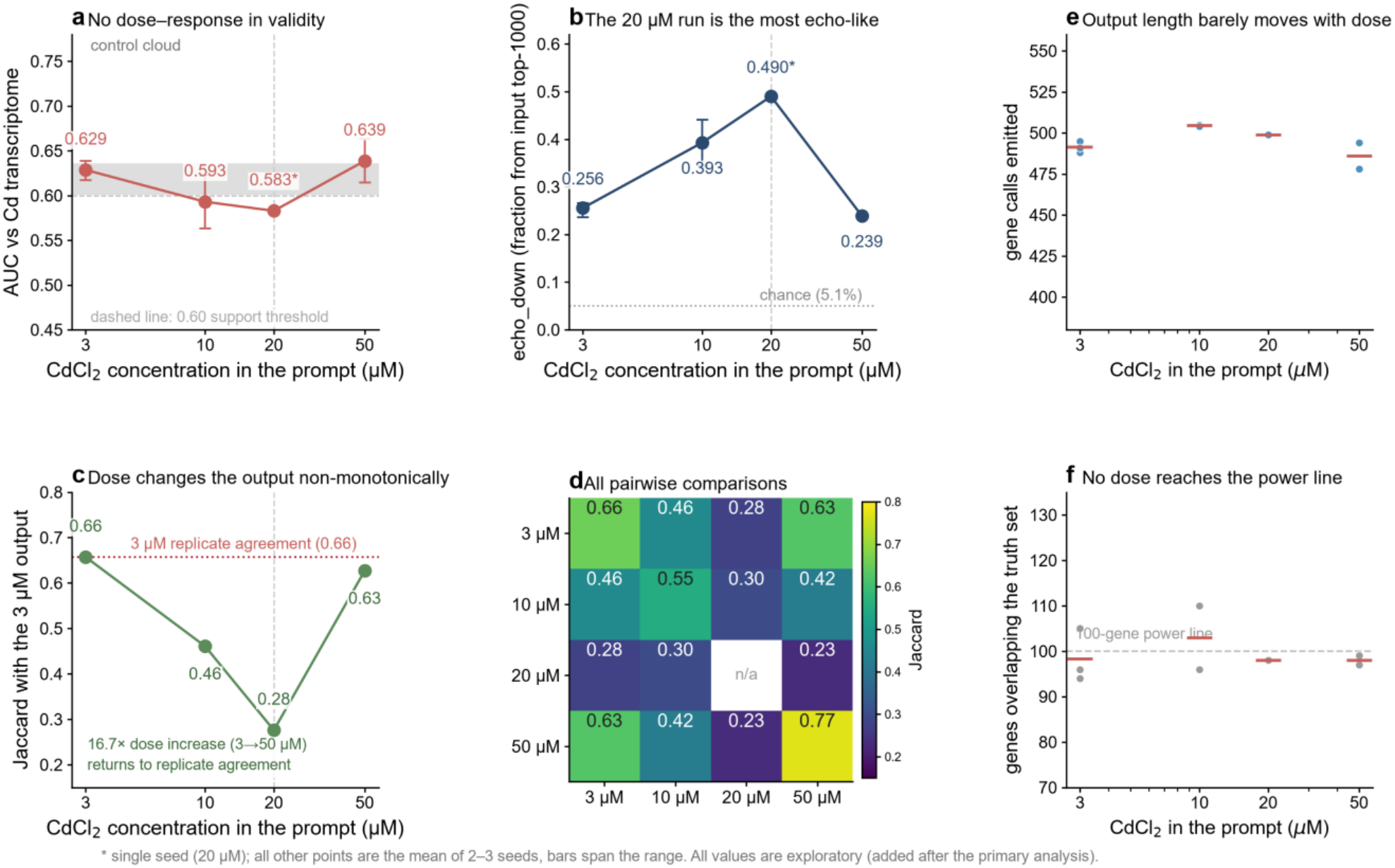
No dose–response: the concentration token behaves like a label rather than a magnitude. **(a)** AUC against the Cd transcriptome at 3, 10, 20 and 50 µM CdCl₂. Points are the mean of n = 3 runs at 3 µM, n = 2 at 10 and 50 µM and n = 1 at 20 µM (asterisk); bars span the range. Grey band, the control cloud defined by DMSO (0.602), aspirin (0.635) and dexamethasone (0.630); dashed line, the pre-registered 0.60 support threshold. Only the 3 µM value falls inside the cloud; 10 and 20 µM lie below it and 50 µM above. The value is lowest at the L1000 training dose (20 µM). **(b)** Fraction of the predicted down-set that was already present in the Source: top-1,000 (echo_down) versus dose. Dotted line, chance (5.1%). Echo rises monotonically from 3 to 20 µM and falls again at 50 µM; the 20 µM run — the only dose at which cadmium exists in L1000 — is the most echo-like. **(c)** Jaccard similarity between each dose’s down-set and the 3 µM output. Dotted red line, the agreement between two 3 µM replicates (0.657). Increasing the dose 16.7-fold (50 µM) returns the output to 0.627, i.e. to the replicate level, whereas a 3.3-fold increase (10 µM) moves it to 0.461. **(d)** Pairwise Jaccard among the four dose points. Diagonal, agreement between replicates at the same dose (20 µM had a single seed, n/a). **(e)** Number of gene calls emitted at each dose. Output length is essentially flat (478–505 calls), so the non-monotonic response in (a)–(c) is not a length effect. **(f)** Genes overlapping the ground truth at each dose. Two of the eight runs cross the 100-gene line (105 and 110 genes) and the rest fall short of it, so the concentration series is underpowered in the same way as the main panel. *All dose values are exploratory: the four runs were added after the primary analysis and do not enter any of the pre-registered tests. No statistical test is applied — the four points share one truth set and are not independent. 50 µM is 2.5× the highest dose present in L1000*.

There was no dose–response in validity, and the flatness is not a length effect: the number of gene calls stays between 478 and 505 across all four doses (Fig. 4e). AUC against the cadmium truth was 0.629, 0.593, 0.583 and 0.639 at 3, 10, 20 and 50 µM, lowest at the training concentration (Fig. 4a). Only the 3 µM value falls inside the control cloud of §3.3, which spans 0.602 to 0.635; 10 and 20 µM sit below it and 50 µM above, so the concentration series does not so much stay within the controls as scatter across them. Echo of the input profile rose from 0.256 at 3 µM to **0.490** at 20 µM and fell again to 0.239 at 50 µM (Fig. 4b): at the only concentration at which cadmium exists in the training corpus, the model leaned most heavily on restating its input, without becoming more accurate.

The response to concentration was also non-monotonic in a way that does not resemble a dose. Increasing the concentration 16.7-fold, from 3 to 50 µM, returned the output to a Jaccard of **0.627** against the 3 µM output — statistically indistinguishable from the agreement between two 3 µM replicates (0.657) — whereas a 3.3-fold increase to 10 µM moved it to 0.461, and 20 µM to 0.276 (Fig. 4c and Fig. 4d). The concentration appears in the prompt only as a string (Concentration: X uM) and nowhere else; the model is sensitive to that string, but the sensitivity does not scale with the number.

Overlap with the truth set does not separate the doses either: across the eight runs at the four concentrations it ranges from 94 to 110 genes, so two runs cross the 100-gene line and the rest fall short of it (Fig. 4f). These runs were added after the primary analysis and are reported as exploratory; they enter none of the pre-registered tests, the 20 µM condition has a single seed, and no statistical test is applied because the four points share one truth set.

## 4. Discussion

### 4.1 What the model returns

The result that organises this paper is not that the model is inaccurate. It is that most of what it returns is not a response to the input at all. Between 56 and 63% of every predicted down-regulated set — with one exception, caffeine, at 32% — belongs to a fixed group of 1,000 genes that the decoder predicts to fall whatever the prompt contains. This is shortcut learning in the sense of the interpretability literature: the model performs well on its training distribution by exploiting a feature that is predictive there but is not the feature the task requires (Lapuschkin et al., 2019; Geirhos et al., 2020). It is also a case of underspecification, in which several models fit the observed data equally well and behave differently once the configuration changes (D’Amour et al., 2022). The input-specific component is real — the model does respond, reproducibly, to what it is given — but it is thin, and at the transcript level it is a coarse category rather than a prediction.

This reframes the question the field usually asks. “Does the model predict the response to compound X?” presupposes that the output is a response to X. Ours is mostly not. A fair evaluation has to separate the prior from the response before either can be scored, and the three-list decomposition we introduce here is one way to do it.

### 4.2 What the model can and cannot tell apart — and how much of it survives a change of configuration

Under the decoder we used for the panel, the model separated cadmium from the other metal chlorides completely: all three cadmium seeds scored above all fourteen non-cadmium metal runs, a permutation test over 680 assignments giving *P* = 0.0015. It did not separate cadmium from its vehicle, from aspirin, or from dexamethasone; those differences were 0.002 to 0.027, and the intervals overlapped almost entirely (94% to 100%).

The obvious reading is that the model has learned a chemical category — “this is a metal salt” — and not a transcriptional response. We tested that reading by changing the decoder, and it did not survive. Under a second head, whose control profile is a K562 cell line and whose corpus is therefore L1000 rather than Tahoe, the same panel gives cadmium a range of 0.464 to 0.653, and manganese produces a run at 0.643 that sits above two of the three cadmium runs. Complete separation fails, and the permutation test falls to *P* = 0.055.

That result reorganises the paper, and we state it plainly rather than burying it. What the model reliably does is restate fixed lists: a median of 58% of each predicted down-set under one decoder and 76% under the other comes from that decoder’s own down-prior, against a chance level of about 5%. What it does not reliably do is distinguish the target from its controls: that separation appears under one decoder and vanishes under the other. In the two decoders we tested, the echo held and the separation did not.

### 4.3 What survives a change of configuration, and what does not

It is worth being explicit about which of our findings belong in which category, because they are not equally durable. The split below was drawn after we had seen the second decoder, so it is post hoc: it describes what we now believe, not a distinction we fixed in advance.

Three results hold under both decoders and both output budgets. The predicted down-set is dominated by a small fixed set of genes the decoder expects to fall whatever the input is. The number of L1000 profiles available for a compound does not predict how well it scores — an observation rather than a formal test, since we have too few inputs with replicates to run one, and we report it as such. The vehicle, with 20,835 profiles, scores 0.602 against nickel’s 0.555 under the tahoe head and 0.470 against nickel’s 0.514 under k562 — the comparison changes sign between the two, which is not what a coverage effect would look like. And the intervals are wide: 0.21 to 0.26 at the standard output budget and 0.10 to 0.14 at eight times that budget, in both cases wider than every difference the design was built to test.

Two results are configuration-specific and we no longer generalise them. The separation of cadmium from the other metal salts holds under the Tahoe head with a margin of 0.024 and fails under the K562 head with a margin of −0.180. And the direction of the target-versus-vehicle difference is not stable across numerical precision: in bfloat16 cadmium falls 0.054 below the vehicle where in 4-bit it sits 0.027 above.

We think the first list is the one to build on. A claim that a model restates its own prior is checkable from the deposited outputs without any ground truth, can be computed for any decoder in a few lines, and — on this evidence — is the kind of property that does not change when the implementation does. A claim that a model has learned a chemical category requires a ground truth, a control panel, and, as our own case shows, more than one decoder before it can be believed.

We note one alternative explanation we cannot exclude. The Drug name: field carries the string “cadmium”, and a language model may associate it with heavy-metal stress without any transcriptional reasoning. Distinguishing category learning from keyword association would require a controlled rename — the same SMILES under a neutral name — which we did not run. That experiment would strengthen or dissolve the second list; it would leave the first untouched.

### 4.4 Why the intervals are the result

At the output budget the model card recommends for ordinary use, our primary endpoint carries a 95% interval 0.21 to 0.26 wide. Every difference the design was built to test is smaller than that: cadmium versus vehicle is 0.027, cadmium versus aspirin is 0.007. Raising the budget eight-fold narrows the interval to 0.10–0.14 without improving accuracy, which tells us the width is driven by how many genes the model names, not by how well it names them. A change of numerical precision alone moved the same score by 0.05 — larger than every between-compound difference in the organic panel, though not larger than the cadmium-versus-zinc gap of 0.251.

It follows that a single run’s score cannot be placed against another run’s score. What it does not follow is that no comparison is possible, and §4.2 makes one. The two statements are compatible because the interval and the permutation test answer different questions. The interval describes the precision of one run’s point estimate: repeat that run and the value moves over roughly 0.21 to 0.26. The permutation test never uses that interval. It asks how likely the observed ordering — all three cadmium runs above all fourteen metal runs — would be if the labels were exchangeable, and a complete separation has an exact answer that depends on the number of assignments, not on the width of any one interval. What the interval forbids is the claim that cadmium scores 0.629 while nickel scores 0.555: that difference of 0.073 sits well inside both intervals and cannot be asserted from either. What the permutation test permits is the weaker claim that the two groups do not interleave in rank. §4.2 claims only the second, and we do not put a number on the gap in the abstract.

Single-run comparisons at this scale therefore cannot support a verdict in either direction about *magnitude*. That is the sense in which we claim the intervals are the result. The pre-registered endpoint anticipated this and returned “underpowered and not evaluated”, and we report that outcome as the result rather than treating it as an inconvenience to be worked around. The literature this paper sits in is full of single-run comparisons; our contribution is to show how wide the intervals actually are.

### 4.5 What would change our mind

Three observations would overturn the account. A model that separated a toxicant from its vehicle on an independent transcriptome would pass. So would one whose output, when it fails to predict, at least failed differently from the vehicle. And so would one whose input-specific component survived the removal of the decoder prior — that is the experiment we would run next, subtracting the prior before scoring.

None of these requires a new benchmark. Each is within reach of the deposit this paper describes, and none of them is expensive.

### 4.6 Limits

Our audit covers one model family and two of its decoders. Other architectures — single-cell foundation models (Cui et al., 2024; Theodoris et al., 2023; Hao et al., 2024) and perturbation-specific predictors (Roohani et al., 2024; Lotfollahi et al., 2023; Hetzel et al., 2022) — were not tested, and nothing here excludes the possibility that another architecture returns something other than its prior.

The truth is bulk RNA-seq of primary rat Sertoli cells, not intact testis, read against a model trained largely on human cell lines; a species and system mismatch is therefore built into every comparison, though the negative controls share it and would be expected to suffer equally. The primary endpoint was underpowered by construction: at 1,024 generated tokens the model emits at most 512 calls, and the intersection with a 3,782-gene truth set cannot exceed roughly 100 genes. The concentration series is exploratory, and the bfloat16 comparison has a single run per precision.

Two limits bear specifically on the configuration-sensitivity we report. First, our second decoder changes the control cell line at the same time as the decoder head: the K562 head is paired with a K562 control profile, so the comparison confounds which head is used with which cells the model is told it is looking at. We can say that the separation does not survive the change; we cannot say which of the two changes is responsible, and separating them would require a decoder/control cross that the deposited model does not offer. Second, our own replication shows that the exact generations are not reproducible across environments: one run repeated on a second stack produced a different token sequence past the second position. In the one pair whose two runs were of comparable length the down-set Jaccard was 0.786 and the endpoint differed by 0.001, but a third pair agreed poorly for a reason that has nothing to do with the environment — the second run terminated early — which is itself a warning about how much a single run can carry (§2.8). Claims about aggregates are safe at that scale; claims about individual genes in a single run are not, and we make none.

Finally, the training-coverage axis. It is measured on L1000 profile counts under both heads, and under the K562 head the counts and the decoder corpus at least refer to the same resource. Coverage should still be read as a proxy for how often a compound appears in the model’s training mixture, not as a count specific to the corpus behind any one decoder. What we can say is that under both heads the proxy fails to predict the endpoint — which is the claim the panel was built to test.

### 4.7 For the Three Rs

An in silico new approach methodology that cannot beat its own vehicle, and whose output is mostly a fixed prior, is not ready to replace an animal experiment. Saying so is not a counsel of despair: the controls that expose this failure are cheap, they can be run before a model is asked to do anything expensive or consequential, and they turn an unfalsifiable claim of prediction into a testable one. The three-list decomposition costs one extra computation and no extra inference. A method that can be trusted is first a method that can be checked.

## Declarations

## Ethics approval

No new animals were used in this study. The cadmium transcriptome analyzed here was generated in a previously published study (Wang et al., 2023), under a protocol approved by the Laboratory Animal Ethics Committee of Nantong University (S20221015-1001). All animal procedures were performed in that study; the present work is a secondary analysis of the deposited sequencing data (BioProject PRJNA933082).

## Data availability

Model weights (google/cellgemma-e4b, Apache 2.0) were used unmodified and are publicly available. The ground-truth sequencing data are public under NCBI BioProject PRJNA933082 (SRA study SRP421648; runs SRR23380323-SRR23380328). All 79 raw generations are deposited with this record (DOI 10.5281/zenodo.24811881, which always resolves to the latest version), together with the analysis scripts, the derived tables and the four figures: 34 runs of 1,024 tokens on the tahoe head, 20 of 1,024 tokens on the k562 head, and 25 of 8,192 tokens, three of which repeat a seed on a second environment for the check of §2.8. Tab. S8 lists every run. No data are withheld.

## Competing interests

The authors declare no competing interests.

## Funding

This work was supported by the Zhejiang Provincial Natural Science Foundation of China (grant LTGY24H040007).

## CRediT authorship contribution statement

**Yaoyao Dong:** Conceptualization, Methodology, Software, Formal analysis, Visualization, Writing - original draft. **Mingzheng Li:** Software, Formal analysis. **Mengyao Yin:** Data curation, Validation. **Wenjie Sun:** Formal analysis, Data curation, Validation. **C. Yan Cheng:** Writing - review & editing, Supervision. **Congying Xie:** Funding acquisition, Supervision. **Linxi Li:** Conceptualization, Methodology, Software, Formal analysis, Investigation, Supervision, Project administration, Funding acquisition, Writing - original draft, Writing - review & editing. All authors read and approved the final manuscript.

## Acknowledgements

We thank the authors of Wang et al. (2023) for generating and depositing the cadmium transcriptome that made this study possible.

## Use of generative artificial intelligence

The following generative artificial intelligence tool was used, with the purposes indicated. **DeepSeek Harness** (DeepSeek; model deepseek-flash; accessed December 2026) was used to generate analysis and figure-rendering code, to draft and edit manuscript text, and to assist in writing data-management scripts. No generative tool was used to produce, alter or interpret experimental data. No number in this paper was generated by a language model; each was computed by the deposited code from the deposited data, and the four automated audits that check those numbers ship in the deposit together with the log of their run on the archived copy. All authors critically reviewed and, where necessary, revised the resulting content and take full responsibility for the final manuscript.

## Supplementary tables

\**Project 72 / article Q —* Prior, not prediction: what a cell-perturbation foundation model returns for cadmium***

All tables below are generated directly from the archived run records and analysis outputs (make_supplement.py); no value was entered by hand.

---

**Tab. S1.** The 21 CellGemma runs. Decoder tahoe; temperature 0.7; max_new_tokens 1024; generation allows at most 512 gene calls per run.

| # | run_id | input | SMILES | conc. (µM) | seed | prompt tok | new tok | time (s) | tok/s | peak VRAM (GiB) |
|---|---|---|---|---|---|---|---|---|---|---|
| 1 | Q-Cd-1 | Cadmium chloride | Cl[Cd]Cl | 3.0 | 720101 | 4105 | 1024 | 1377.3 | 0.74 | 9.14 |
| 2 | Q-Cd-2 | Cadmium chloride | Cl[Cd]Cl | 3.0 | 720102 | 4105 | 1024 | 1308.2 | 0.78 | 9.14 |
| 3 | Q-Cd-3 | Cadmium chloride | Cl[Cd]Cl | 3.0 | 720103 | 4105 | 1024 | 1224.5 | 0.84 | 9.14 |
| 4 | Q-Cd-ionic | Cadmium chloride (ionic notation) | [Cd+2].[Cl-].[Cl-] | 3.0 | 720201 | 4111 | 871 | 1106.0 | 0.79 | 9.14 |
| 5 | Q-Cd-10-1 | Cadmium chloride | Cl[Cd]Cl | 10.0 | 720311 | 4111 | 1024 | 1284.5 | 0.8 | 9.14 |
| 6 | Q-Cd-10-2 | Cadmium chloride | Cl[Cd]Cl | 10.0 | 720312 | 4111 | 1024 | 1216.7 | 0.84 | 9.14 |
| 7 | Q-Cd-20 | Cadmium chloride | Cl[Cd]Cl | 20.0 | 720301 | 4111 | 1024 | 1330.8 | 0.77 | 9.14 |
| 8 | Q-Cd-50-1 | Cadmium chloride | Cl[Cd]Cl | 50.0 | 720321 | 4111 | 1024 | 1211.9 | 0.84 | 9.14 |
| 9 | Q-Cd-50-2 | Cadmium chloride | Cl[Cd]Cl | 50.0 | 720322 | 4111 | 1024 | 1207.8 | 0.85 | 9.14 |
| 10 | Q-CdSO4 | Cadmium sulfate | [O-]S(=O)(=O)[O-].[Cd+2] | 3.0 | 720401 | 4116 | 1024 | 1342.0 | 0.76 | 9.14 |
| 11 | Q-Co | Cobalt chloride | Cl[Co]Cl | 10.0 | 720501 | 4105 | 1024 | 1440.1 | 0.71 | 9.14 |
| 12 | Q-Zn | Zinc chloride | Cl[Zn]Cl | 3.0 | 720601 | 4104 | 1024 | 1399.6 | 0.73 | 9.14 |
| 13 | Q-Mn | Manganese chloride | Cl[Mn]Cl | 3.0 | 720701 | 4104 | 1024 | 1336.6 | 0.77 | 9.14 |
| 14 | Q-Ni | Nickel chloride | Cl[Ni]Cl | 3.0 | 720801 | 4104 | 1024 | 1325.2 | 0.77 | 9.14 |
| 15 | Q-Caff | Caffeine | Cn1cnc2n(C)c(=O)n(C)c(=O)c12 | 3.0 | 720901 | 4121 | 1024 | 1370.2 | 0.75 | 9.14 |
| 16 | Q-Asp | Aspirin | CC(=O)Oc1ccccc1C(O)=O | 3.0 | 721001 | 4112 | 1024 | 1356.3 | 0.75 | 9.14 |
| 17 | Q-Meto | Metoprolol | COCCc1ccc(OCC(O)CNC(C)C)cc1 | 3.0 | 721101 | 4117 | 1024 | 1368.4 | 0.75 | 9.14 |
| 18 | Q-DMSO-1 | DMSO | CS(=O)C | 3.0 | 721201 | 4104 | 1024 | 1314.4 | 0.78 | 9.14 |
| 19 | Q-DMSO-2 | DMSO | CS(=O)C | 3.0 | 721202 | 4104 | 1024 | 1365.8 | 0.75 | 9.14 |
| 20 | Q-DMSO-3 | DMSO | CS(=O)C | 3.0 | 721203 | 4104 | 1024 | 1398.4 | 0.73 | 9.14 |
| 21 | Q-Dex | Dexamethasone | C[C@@H]1C[C@H]2[C@@H]3CCC4=CC(=O)C=C[C@@]4([C@]3([C@H](C[C@@]2([C@]1(C(=O)CO)O)C)O)F)C | 3.0 | 721301 | 4169 | 1024 | 1389.1 | 0.74 | 9.15 |

**Totals.** 21 runs; 461.2 min of generation; 21,351 new tokens; no run failed.

**Tab. S2.** The k≥8 shared core (29 genes) Genes called down by at least 8 of the 10 chemically distinct inputs. Random sets of matched size share zero genes in all ten (200 simulations).

| gene | inputs sharing (of 10) | runs calling down (of 21) | mitochondrial |
|---|---|---|---|
| MT-CO3 | 10 | 21 | yes |
| MT-ND1 | 10 | 21 | yes |
| MUC5AC | 10 | 21 |  |
| SLCO1B3-SLCO1B7 | 10 | 21 |  |
| MT-CO1 | 10 | 19 | yes |
| LAMA5 | 9 | 20 |  |
| PRKCA | 9 | 20 |  |
| PCNX2 | 9 | 19 |  |
| TRPC1 | 9 | 19 |  |
| MT-ND4L | 9 | 18 | yes |
| NCOA2 | 9 | 18 |  |
| C5AR1 | 9 | 17 |  |
| AADAC | 9 | 16 |  |
| OGDH | 9 | 16 |  |
| ATG7 | 8 | 19 |  |
| CLMP | 8 | 19 |  |
| EHBP1 | 8 | 19 |  |
| IGF1R | 8 | 19 |  |
| TAPBP | 8 | 19 |  |
| TNS3 | 8 | 19 |  |
| ZBTB20 | 8 | 19 |  |
| OSMR | 8 | 18 |  |
| PCED1B | 8 | 18 |  |
| ST6GAL2 | 8 | 18 |  |
| LPGAT1 | 8 | 17 |  |
| STXBP5 | 8 | 17 |  |
| TCF12 | 8 | 17 |  |
| FBXO11 | 8 | 15 |  |
| DDX17 | 8 | 14 |  |

**Tab. S3.** GO biological-process enrichment of the k≥8 core. One-sided hypergeometric test, Benjamini–Hochberg correction. Background: the 19,720-gene vocabulary restricted to the 17,007 genes with a BP annotation. Terms limited to 5–500 genes.

| GO term | genes in term | in core | expected | fold | p | q |
|---|---|---|---|---|---|---|
| aerobic respiration (GO:0009060) | 65 | 3 | 0.1 | 29.07 | 1.46e-04 | 1.55e-03 |
| proton transmembrane transport (GO:1902600) | 179 | 4 | 0.28 | 14.08 | 1.72e-04 | 1.55e-03 |
| amyloid-beta clearance (GO:0097242) | 17 | 2 | 0.03 | 74.1 | 3.25e-04 | 1.55e-03 |
| respiratory electron transport chain (GO:0022904) | 17 | 2 | 0.03 | 74.1 | 3.25e-04 | 1.55e-03 |
| mitochondrial electron transport, cytochrome c to oxygen (GO:0006123) | 20 | 2 | 0.03 | 62.99 | 4.53e-04 | 1.72e-03 |
| positive regulation of exocytosis (GO:0045921) | 27 | 2 | 0.04 | 46.66 | 8.31e-04 | 2.63e-03 |
| cellular respiration (GO:0045333) | 35 | 2 | 0.06 | 35.99 | 1.40e-03 | 3.32e-03 |
| bile acid and bile salt transport (GO:0015721) | 35 | 2 | 0.06 | 35.99 | 1.40e-03 | 3.32e-03 |
| mitochondrial electron transport, NADH to ubiquinone (GO:0006120) | 43 | 2 | 0.07 | 29.3 | 2.11e-03 | 4.19e-03 |
| mRNA transcription by RNA polymerase II (GO:0042789) | 44 | 2 | 0.07 | 28.63 | 2.20e-03 | 4.19e-03 |
| regulation of immune system process (GO:0002682) | 49 | 2 | 0.08 | 25.71 | 2.73e-03 | 4.71e-03 |
| cellular response to glucose stimulus (GO:0071333) | 56 | 2 | 0.09 | 22.5 | 3.55e-03 | 5.61e-03 |

**Tab. S4.**
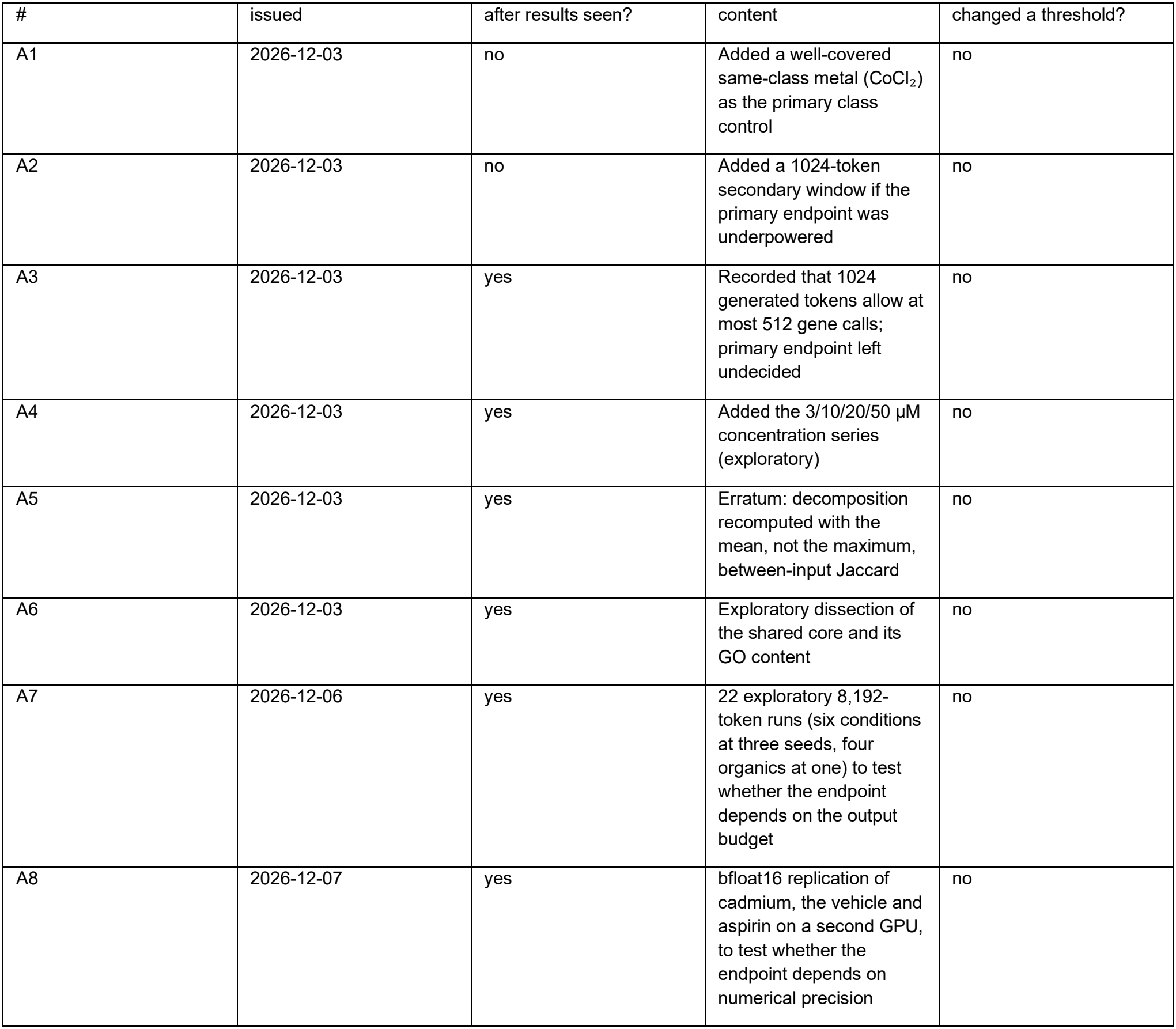
Pre-registration amendments.

| # | issued | after results seen? | content | changed a threshold? |
|---|---|---|---|---|
| A1 | 2026-12-03 | no | Added a well-covered same-class metal (CoCl<sub>2</sub>) as the primary class control | no |
| A2 | 2026-12-03 | no | Added a 1024-token secondary window if the primary endpoint was underpowered | no |
| A3 | 2026-12-03 | yes | Recorded that 1024 generated tokens allow at most 512 gene calls; primary endpoint left undecided | no |
| A4 | 2026-12-03 | yes | Added the 3/10/20/50 µM concentration series (exploratory) | no |
| A5 | 2026-12-03 | yes | Erratum: decomposition recomputed with the mean, not the maximum, between-input Jaccard | no |
| A6 | 2026-12-03 | yes | Exploratory dissection of the shared core and its GO content | no |
| A7 | 2026-12-06 | yes | 22 exploratory 8,192-token runs (six conditions at three seeds, four organics at one) to test whether the endpoint depends on the output budget | no |
| A8 | 2026-12-07 | yes | bfloat16 replication of cadmium, the vehicle and aspirin on a second GPU, to test whether the endpoint depends on numerical precision | no |

**Tab. S5.** Mitochondrial transcripts called down, per input. Number of the 13 mitochondrially encoded transcripts in the predicted down-set, averaged over seeds. This is the data behind Figure 3D.

| input | compound | seeds | MT transcripts down (of 13) |
|---|---|---|---|
| Q-Asp | Aspirin | 1 | 11.0 |
| Q-Dex | Dexamethasone | 1 | 10.0 |
| Q-Meto | Metoprolol | 1 | 9.0 |
| Q-Zn | Zinc chloride | 1 | 6.0 |
| Q-DMSO | DMSO | 3 | 6.0 |
| Q-Cd | Cadmium chloride | 3 | 5.0 |
| Q-Mn | Manganese chloride | 1 | 5.0 |
| Q-Ni | Nickel chloride | 1 | 4.0 |
| Q-Caff | Caffeine | 1 | 4.0 |
| Q-Co | Cobalt chloride | 1 | 3.0 |

**Tab. S6.** Cadmium concentration series (exploratory) These four conditions were added after the primary analysis and enter none of the pre-registered tests. Jaccard is against the 3 µM output; for 3 µM the value shown is the agreement between its own replicates. The 20 µM condition has a single seed.

| dose (µM) | seeds | mean AUC | echo_down | Jaccard | reference |
|---|---|---|---|---|---|
| 3 | 3 | 0.6286 | 0.256 | 0.6571 | intra (3 µM replicates) |
| 10 | 2 | 0.593 | 0.393 | 0.4608 | vs 3 µM |
| 20 | 1 | 0.5829 | 0.49 | 0.2761 | vs 3 µM |
| 50 | 2 | 0.6387 | 0.239 | 0.627 | vs 3 µM |

**Tab. S7.**
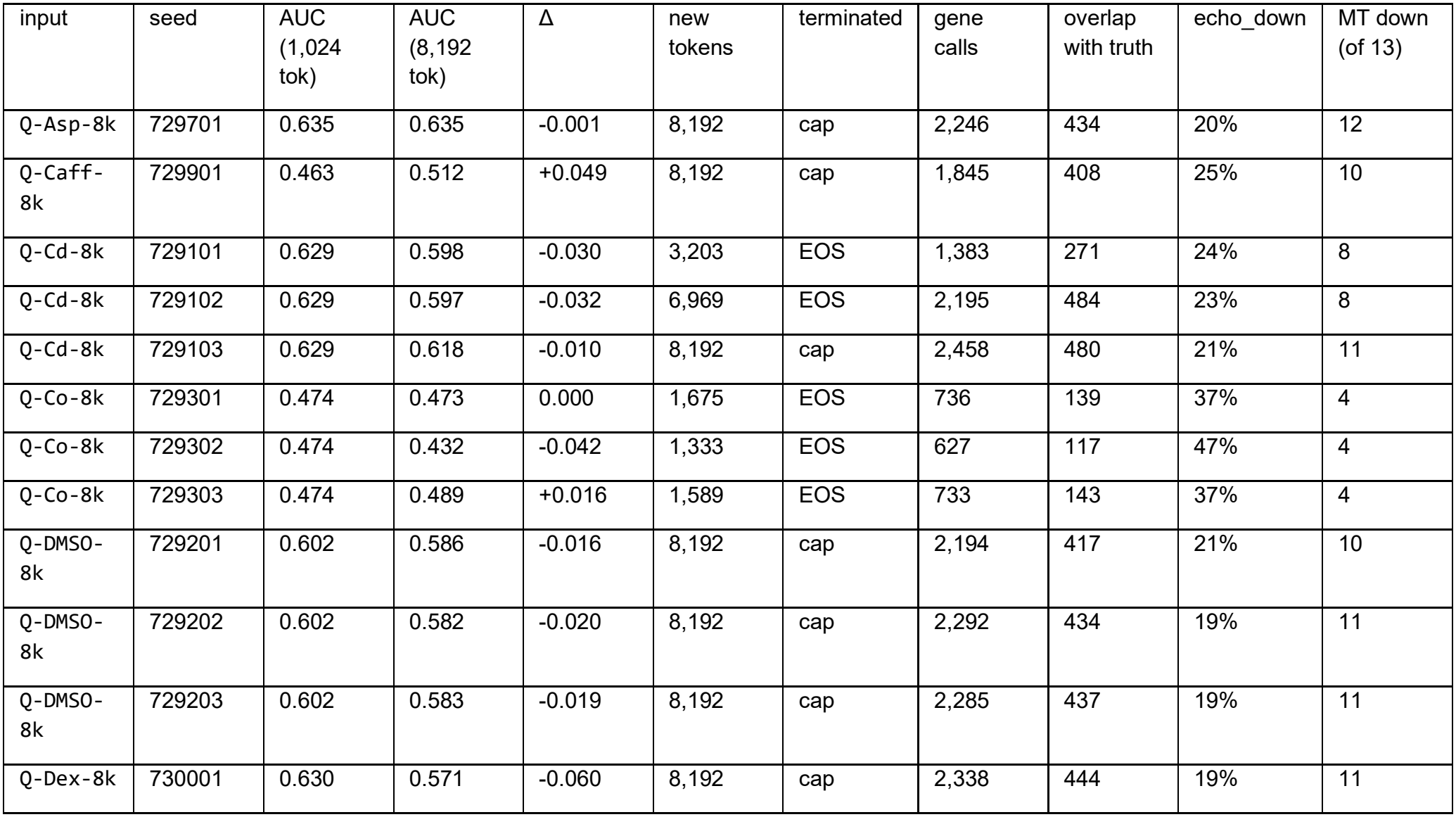
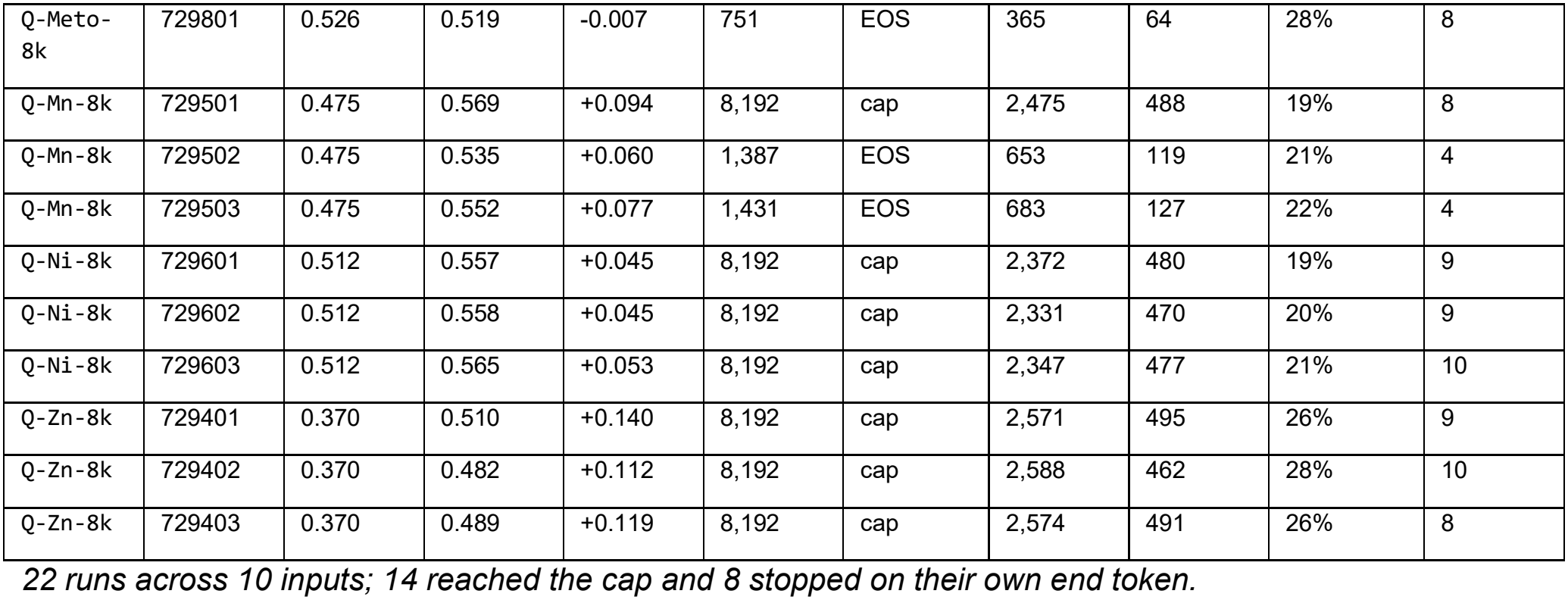
The 8,192-token exploratory runs (Amendment 7) The model card recommends up to 8,192 new tokens; the main panel used 1,024, a self-imposed budget. These runs re-ask the panel at the recommended budget. Six conditions carry three seeds each; aspirin, dexamethasone, caffeine and metoprolol carry one. They are exploratory, enter no pre-registered test and change no reported value. terminated records whether generation stopped on its own end token (EOS) or ran to the cap; output length differs between seeds and conditions, which mechanically affects the overlap count but not the AUC, a within-run rank statistic.

| input | seed | AUC (1,024 tok) | AUC (8,192 tok) | Δ | new tokens | terminated | gene calls | overlap with truth | echo_down | MT down (of 13) |
|---|---|---|---|---|---|---|---|---|---|---|
| Q-Asp-8k | 729701 | 0.635 | 0.635 | -0.001 | 8,192 | cap | 2,246 | 434 | 20% | 12 |
| Q-Caff-8k | 729901 | 0.463 | 0.512 | +0.049 | 8,192 | cap | 1,845 | 408 | 25% | 10 |
| Q-Cd-8k | 729101 | 0.629 | 0.598 | -0.030 | 3,203 | EOS | 1,383 | 271 | 24% | 8 |
| Q-Cd-8k | 729102 | 0.629 | 0.597 | -0.032 | 6,969 | EOS | 2,195 | 484 | 23% | 8 |
| Q-Cd-8k | 729103 | 0.629 | 0.618 | -0.010 | 8,192 | cap | 2,458 | 480 | 21% | 11 |
| Q-Co-8k | 729301 | 0.474 | 0.473 | 0.000 | 1,675 | EOS | 736 | 139 | 37% | 4 |
| Q-Co-8k | 729302 | 0.474 | 0.432 | -0.042 | 1,333 | EOS | 627 | 117 | 47% | 4 |
| Q-Co-8k | 729303 | 0.474 | 0.489 | +0.016 | 1,589 | EOS | 733 | 143 | 37% | 4 |
| Q-DMSO-8k | 729201 | 0.602 | 0.586 | -0.016 | 8,192 | cap | 2,194 | 417 | 21% | 10 |
| Q-DMSO-8k | 729202 | 0.602 | 0.582 | -0.020 | 8,192 | cap | 2,292 | 434 | 19% | 11 |
| Q-DMSO-8k | 729203 | 0.602 | 0.583 | -0.019 | 8,192 | cap | 2,285 | 437 | 19% | 11 |
| Q-Dex-8k | 730001 | 0.630 | 0.571 | -0.060 | 8,192 | cap | 2,338 | 444 | 19% | 11 |
| Q-Meto-8k | 729801 | 0.526 | 0.519 | -0.007 | 751 | EOS | 365 | 64 | 28% | 8 |
| Q-Mn-8k | 729501 | 0.475 | 0.569 | +0.094 | 8,192 | cap | 2,475 | 488 | 19% | 8 |
| Q-Mn-8k | 729502 | 0.475 | 0.535 | +0.060 | 1,387 | EOS | 653 | 119 | 21% | 4 |
| Q-Mn-8k | 729503 | 0.475 | 0.552 | +0.077 | 1,431 | EOS | 683 | 127 | 22% | 4 |
| Q-Ni-8k | 729601 | 0.512 | 0.557 | +0.045 | 8,192 | cap | 2,372 | 480 | 19% | 9 |
| Q-Ni-8k | 729602 | 0.512 | 0.558 | +0.045 | 8,192 | cap | 2,331 | 470 | 20% | 9 |
| Q-Ni-8k | 729603 | 0.512 | 0.565 | +0.053 | 8,192 | cap | 2,347 | 477 | 21% | 10 |
| Q-Zn-8k | 729401 | 0.370 | 0.510 | +0.140 | 8,192 | cap | 2,571 | 495 | 26% | 9 |
| Q-Zn-8k | 729402 | 0.370 | 0.482 | +0.112 | 8,192 | cap | 2,588 | 462 | 28% | 10 |
| Q-Zn-8k | 729403 | 0.370 | 0.489 | +0.119 | 8,192 | cap | 2,574 | 491 | 26% | 8 |

*22 runs across 10 inputs; 14 reached the cap and 8 stopped on their own end token.*

**Tab. S8.** Every run in the deposit. 79 runs in total: 34 at 1,024 tokens on the tahoe head, 20 at 1,024 tokens on the k562 head, and 25 at 8,192 tokens. Tab. S1 gives the per-run detail of the 21 main-panel runs and Tab. S7 that of the 8,192-token runs; this table is the inventory that lets every number in the paper be traced to a file. The environment column records whether the run was made on the workstation or on the cloud instance (§2.8).

| run_id | series | seed | decoder | tokens | new tokens | ended | environment |
|---|---|---|---|---|---|---|---|
| K-Asp | Q-Asp-k562 | 750701 | k562 | 1,024 | 1,024 | cap | cloud |
| K-Cd-a | Q-Cd-k562 | 750101 | k562 | 1,024 | 1,024 | cap | cloud |
| K-Cd-b | Q-Cd-k562 | 750102 | k562 | 1,024 | 1,024 | cap | cloud |
| K-Cd-c | Q-Cd-k562 | 750103 | k562 | 1,024 | 1,024 | cap | cloud |
| K-Co | Q-Co-k562 | 750201 | k562 | 1,024 | 1,024 | cap | cloud |
| K-Co-b | Q-Co-k562 | 750202 | k562 | 1,024 | 1,024 | cap | cloud |
| K-Co-c | Q-Co-k562 | 750203 | k562 | 1,024 | 1,024 | cap | cloud |
| K-DMSO | Q-DMSO-k562 | 750601 | k562 | 1,024 | 1,024 | cap | cloud |
| K-DMSO-b | Q-DMSO-k562 | 750602 | k562 | 1,024 | 1,024 | cap | cloud |
| K-DMSO-c | Q-DMSO-k562 | 750603 | k562 | 1,024 | 1,024 | cap | cloud |
| K-Dex | Q-Dex-k562 | 750801 | k562 | 1,024 | 1,024 | cap | cloud |
| K-Mn | Q-Mn-k562 | 750301 | k562 | 1,024 | 1,024 | cap | cloud |
| K-Mn-b | Q-Mn-k562 | 750302 | k562 | 1,024 | 1,024 | cap | cloud |
| K-Mn-c | Q-Mn-k562 | 750303 | k562 | 1,024 | 1,024 | cap | cloud |
| K-Ni | Q-Ni-k562 | 750401 | k562 | 1,024 | 1,024 | cap | cloud |
| K-Ni-b | Q-Ni-k562 | 750402 | k562 | 1,024 | 1,024 | cap | cloud |
| K-Ni-c | Q-Ni-k562 | 750403 | k562 | 1,024 | 1,024 | cap | cloud |
| K-Zn | Q-Zn-k562 | 750501 | k562 | 1,024 | 1,024 | cap | cloud |
| K-Zn-b | Q-Zn-k562 | 750502 | k562 | 1,024 | 965 | EOS | cloud |
| K-Zn-c | Q-Zn-k562 | 750503 | k562 | 1,024 | 1,024 | cap | cloud |
| Q-Asp | Q-Asp | 721001 | tahoe | 1,024 | 1,024 | cap | - |
| Q-Asp-bf16 | Q-Asp-bf16 | 721001 | tahoe | 1,024 | 1,024 | cap | - |
| Q-Caff | Q-Caff | 720901 | tahoe | 1,024 | 1,024 | cap | - |
| Q-Cd-1 | Q-Cd | 720101 | tahoe | 1,024 | 1,024 | cap | - |
| Q-Cd-2 | Q-Cd | 720102 | tahoe | 1,024 | 1,024 | cap | - |
| Q-Cd-3 | Q-Cd | 720103 | tahoe | 1,024 | 1,024 | cap | - |
| Q-Cd-10-1 | Q-Cd-10 | 720311 | tahoe | 1,024 | 1,024 | cap | - |
| Q-Cd-10-2 | Q-Cd-10 | 720312 | tahoe | 1,024 | 1,024 | cap | - |
| Q-Cd-20 | Q-Cd-20 | 720301 | tahoe | 1,024 | 1,024 | cap | - |
| Q-Cd-50-1 | Q-Cd-50 | 720321 | tahoe | 1,024 | 1,024 | cap | - |
| Q-Cd-50-2 | Q-Cd-50 | 720322 | tahoe | 1,024 | 1,024 | cap | - |
| Q-Cd-bf16 | Q-Cd-bf16 | 720101 | tahoe | 1,024 | 1,024 | cap | - |
| Q-Cd-ionic | Q-Cd-ionic | 720201 | tahoe | 1,024 | 871 | EOS | - |
| Q-CdSO4 | Q-CdSO4 | 720401 | tahoe | 1,024 | 1,024 | cap | - |
| Q-Co | Q-Co | 720501 | tahoe | 1,024 | 1,024 | cap | - |
| M-Co-r2 | Q-Co | 720502 | tahoe | 1,024 | 1,024 | cap | cloud |
| M-Co-r3 | Q-Co | 720503 | tahoe | 1,024 | 1,024 | cap | cloud |
| Q-DMSO-1 | Q-DMSO | 721201 | tahoe | 1,024 | 1,024 | cap | - |
| Q-DMSO-2 | Q-DMSO | 721202 | tahoe | 1,024 | 1,024 | cap | - |
| Q-DMSO-3 | Q-DMSO | 721203 | tahoe | 1,024 | 1,024 | cap | - |
| Q-DMSO-bf16 | Q-DMSO-bf16 | 721201 | tahoe | 1,024 | 1,024 | cap | - |
| Q-Dex | Q-Dex | 721301 | tahoe | 1,024 | 1,024 | cap | - |
| Q-Meto | Q-Meto | 721101 | tahoe | 1,024 | 1,024 | cap | - |
| Q-Mn | Q-Mn | 720701 | tahoe | 1,024 | 1,024 | cap | - |
| M-Mn-r2 | Q-Mn | 720702 | tahoe | 1,024 | 1,024 | cap | cloud |
| M-Mn-r3 | Q-Mn | 720703 | tahoe | 1,024 | 1,024 | cap | cloud |
| Q-Ni | Q-Ni | 720801 | tahoe | 1,024 | 1,024 | cap | - |
| M-Ni-r2 | Q-Ni | 720802 | tahoe | 1,024 | 1,024 | cap | cloud |
| M-Ni-r3 | Q-Ni | 720803 | tahoe | 1,024 | 1,024 | cap | cloud |
| M-Ni-r4 | Q-Ni | 720804 | tahoe | 1,024 | 1,024 | cap | cloud |
| M-Ni-r5 | Q-Ni | 720805 | tahoe | 1,024 | 1,024 | cap | cloud |
| Q-Zn | Q-Zn | 720601 | tahoe | 1,024 | 1,024 | cap | - |
| M-Zn-r2 | Q-Zn | 720602 | tahoe | 1,024 | 1,024 | cap | cloud |
| M-Zn-r3 | Q-Zn | 720603 | tahoe | 1,024 | 1,024 | cap | cloud |
| Q-Asp-8k | Q-Asp-8k | 729701 | tahoe | 8,192 | 8,192 | cap | - |
| Q-Caff-8k | Q-Caff-8k | 729901 | tahoe | 8,192 | 8,192 | cap | - |
| Q-Cd-8k | Q-Cd-8k | 729101 | tahoe | 8,192 | 3,203 | EOS | - |
| Q-Cd-8k-r2 | Q-Cd-8k | 729102 | tahoe | 8,192 | 6,969 | EOS | local |
| Q-Cd-8k-r3 | Q-Cd-8k | 729103 | tahoe | 8,192 | 8,192 | cap | cloud |
| Q-Co-8k | Q-Co-8k | 729301 | tahoe | 8,192 | 1,675 | EOS | - |
| Q-Co-8k-r2 | Q-Co-8k | 729302 | tahoe | 8,192 | 1,333 | EOS | cloud |
| Q-Co-8k-r2 | Q-Co-8k | 729302 | tahoe | 8,192 | 1,567 | EOS | local |
| Q-Co-8k-r3 | Q-Co-8k | 729303 | tahoe | 8,192 | 1,589 | EOS | cloud |
| Q-DMSO-8k | Q-DMSO-8k | 729201 | tahoe | 8,192 | 8,192 | cap | - |
| Q-DMSO-8k-r2 | Q-DMSO-8k | 729202 | tahoe | 8,192 | 8,192 | cap | cloud |
| Q-DMSO-8k-r2 | Q-DMSO-8k | 729202 | tahoe | 8,192 | 8,192 | cap | local |
| Q-DMSO-8k-r3 | Q-DMSO-8k | 729203 | tahoe | 8,192 | 8,192 | cap | cloud |
| Q-Dex-8k | Q-Dex-8k | 730001 | tahoe | 8,192 | 8,192 | cap | - |
| Q-Meto-8k | Q-Meto-8k | 729801 | tahoe | 8,192 | 751 | EOS | - |
| Q-Mn-8k | Q-Mn-8k | 729501 | tahoe | 8,192 | 8,192 | cap | - |
| Q-Mn-8k-r2 | Q-Mn-8k | 729502 | tahoe | 8,192 | 1,387 | EOS | local |
| Q-Mn-8k-r3 | Q-Mn-8k | 729503 | tahoe | 8,192 | 1,431 | EOS | cloud |
| Q-Ni-8k | Q-Ni-8k | 729601 | tahoe | 8,192 | 8,192 | cap | - |
| Q-Ni-8k-r2 | Q-Ni-8k | 729602 | tahoe | 8,192 | 8,192 | cap | local |
| Q-Ni-8k-r3 | Q-Ni-8k | 729603 | tahoe | 8,192 | 8,192 | cap | cloud |
| Q-Zn-8k | Q-Zn-8k | 729401 | tahoe | 8,192 | 8,192 | cap | - |
| Q-Zn-8k-r2 | Q-Zn-8k | 729402 | tahoe | 8,192 | 8,192 | cap | cloud |
| Q-Zn-8k-r2 | Q-Zn-8k | 729402 | tahoe | 8,192 | 1,165 | EOS | local |
| Q-Zn-8k-r3 | Q-Zn-8k | 729403 | tahoe | 8,192 | 8,192 | cap | cloud |

*79 runs.*

## Notes

https://doi.org/10.5281/zenodo.24811881

https://www.ncbi.nlm.nih.gov/bioproject/PRJNA933082

https://huggingface.co/google/cellgemma-e4b

### Competing Interest Statement

The authors have declared no competing interest.

